# Integrated multimodal profiling reveals spatially organized tissue-state remodeling along the tubular–villous axis in colorectal adenomas

**DOI:** 10.64898/2026.12.20.774562

**Authors:** Zedong Hu, Mark Eastwood, Piotr Keller, Ke Yin, Ben Van den Bosch, Yasmine Morsa, Fausto D. Velez-Bravo, Aimée Selten, Michaël Devloo, Maria Luisa Ratto, August Winderickx, Yourae Hong, Sara Verbandt, Tristan Vanoverbeke, Gerard Lynch, Alexandra S McLaren, Natalie Fisher, Niels Vandermeulen, Emilie Van Vyve, Anxo Martinez-Ordoñez, Angeles Duran, Aula Ammar, Katy Vandereyken, Thomas McKee, Fred T Bosman, Paméla Baldin, Gert De Hertogh, Xavier Sagaert, Pieter Demetter, Gertjan Rasschaert, Raf Bisschops, Véronique Van der Voort, Philippe Leclercq, Philip Dunne, Stefan Naulaerts, María T Diaz-Meco, Jorge Moscat, Alejandro Sifrim, Thierry Voet, Stephen McSorley, Joanne Edwards, Fayyaz Minhas, Sabine Tejpar, Hubert Piessevaux

## Abstract

Tubulovillous adenomas (TVAs) are colorectal premalignant lesions with variable tubular and villous architecture, but the biological basis of this heterogeneity remains unclear. We integrated bulk and single-cell transcriptomics, spatial profiling, multiplex imaging and quantitative histomorphology to investigate epithelial remodeling along the tubular–villous axis, using tubular adenomas and colorectal cancer as references. TVA retained WNT/stem programs typical of conventional adenomas while also containing regenerative epithelial states enriched for fetal-like and metaplastic programs, which showed transcriptional similarity to colorectal cancer-associated epithelial states. These programs were spatially organized, with WNT/stem features enriched in tubular regions and regenerative programs in villous regions accompanied by stromal and myeloid remodeling. Across 909 TVAs, increasing villous architecture was associated with epithelial and nuclear reorganization, reduced intestinal differentiation, and regenerative programs linked to KRAS mutation and TGF-β/YAP-related activity. Villous-associated transcriptional remodeling was associated with high-grade dysplasia, whereas higher whole-lesion villous scores were associated with subsequent advanced metachronous lesions. Together, these findings identify villous architecture as a quantitative readout of spatially organized epithelial and microenvironmental remodeling in premalignant colorectal adenomas, with distinct pathological and clinical associations.

## Introduction

Genetic, epigenetic and epithelial-state diversification emerge early during colorectal tumorigenesis^1–6^. Single-cell studies have identified distinct molecular routes through premalignancy: conventional adenomas are characterized by APC/WNT-dependent expansion of intestinal stem-like programs, whereas serrated lesions more often show BRAF-associated gastric and metaplastic epithelial programs together with distinct microenvironmental changes^7–9^. These findings establish epithelial state as an important feature of early colorectal tumorigenesis, but leave substantial heterogeneity within the conventional adenoma pathway unexplained.

One of the most visible forms of this heterogeneity is villous architecture. Conventional adenomas are classified as tubular adenomas (TAs), tubulovillous adenomas (TVAs) or villous adenomas (VAs) according to the extent of villous morphology^10^. Villous histology is associated with more advanced pathology and increased risk of subsequent colorectal neoplasia^11–14^. For example, a large population-based study reported a graded increase in long-term colorectal cancer incidence across adenoma subtypes compared with the general population, from TAs (HR, 1.41; 95% CI, 1.30–1.52) to TVAs (HR, 2.56; 95% CI, 2.36–2.78) and VAs (HR, 3.82; 95% CI, 3.07–4.76)^11^. Molecular differences also accompany the appearance of villous features. Even limited villous change has been associated with molecular alterations characteristic of TVAs^15^, and activating KRAS mutations are enriched in adenomas with villous components^15–19^. More recent genomic and multi-omic studies have likewise reported increasing chromosomal instability across tubular, tubulovillous and villous adenomas, together with subtype-associated methylation, copy-number and WNT-pathway differences^20,21^. However, these associations do not explain what villous architecture represents biologically or how epithelial and microenvironmental states are organized along the tubular–villous axis.

Epithelial differentiation provides an important clue. Conventional adenomas retain intestinal lineage and WNT/stem-associated programs, with CDX2 and SATB2 contributing to intestinal and colonic epithelial identity^7,22–24^. In contrast, serrated lesions show more prominent gastric metaplastic differentiation, including MUC5AC expression, and experimental models show that BRAF V600E can cooperate with CDX2 loss to promote serrated morphology and gastric-lineage features^7,25–27^. Gastric mucin expression is nevertheless not restricted to the serrated pathway: MUC5AC and MUC6 have also been reported in conventional colorectal adenomas, particularly those with villous components^28–30^. These observations raise the possibility that villous remodeling involves acquisition of regenerative or metaplastic features within an epithelium that retains conventional adenoma-associated programs, rather than complete replacement of intestinal identity.

TVA provides a particularly useful setting in which to examine this possibility. By definition, these lesions contain both tubular and villous components^10^, providing a histological axis along which epithelial biology can be examined within the same lesion type. This allows us to ask whether tubular–villous variation reflects changes in epithelial-state balance, whether these states are associated with distinct stromal and immune environments, and whether the same biological variation can be detected across lesions. Although previous single-cell and spatial studies have shown that epithelial and microenvironmental states change during colorectal tumorigenesis^6–9^, the spatial organization underlying tubular–villous heterogeneity remains poorly defined. Moreover, most studies have relied on categorical histological classification, leaving continuous variation in villous architecture within TVAs largely unexplored, despite the established clinical relevance of villous histology^11–14,31^.

Here, we used continuous, quantitative assessment of villous architecture to investigate how tissue morphology relates to epithelial states and their microenvironment within colorectal adenomas. We integrated single-cell and spatial transcriptomics with tissue imaging to examine regional epithelial and microenvironmental organization along the tubular–villous axis, and analyzed whole-lesion villous architecture across 909 TVAs in relation to transcriptional programs, nuclear morphology, somatic mutation status and clinical outcomes. TVA retained conventional WNT/stem-like epithelium alongside regenerative states with fetal-like and metaplastic features. These programs were spatially segregated: stem-associated features predominated in tubular regions, whereas regenerative epithelium occupied villous regions with stromal–myeloid remodeling. Across lesions, quantitative villous architecture tracked epithelial and nuclear reorganization and clinically relevant heterogeneity. Thus, villous architecture provides a measurable tissue-level readout of spatially organized epithelial remodeling within premalignant colorectal adenomas.

## Results

### Study design and multimodal profiling strategy

We assembled a single-cell atlas spanning normal colon, TA, TVA and colorectal cancer, combining previously published data from Hong et al.^32^ with additional samples generated in the present study (Figure S1A; Table S1). This enabled comparison of epithelial states across the adenoma–carcinoma continuum, together with characterization of associated stromal and immune populations. External human polyp data^7^ and published mouse APC and APC+KRAS epithelial datasets^32^ provided references to place these epithelial states in the context of previously defined premalignant and genotype-associated programs, while an independent colorectal cancer cohort (GSE39582)^33^ was used to examine the relevance of related epithelial states in established disease.

We examined the spatial organization of these states using four newly generated Xenium sections and previously published whole-transcriptome CosMx data from Crowell et al.^34^, together with multiplex immunohistochemistry and RNAscope (Figure S1A; Table S1). The Xenium sections comprised one normal colon, one TA and two TVAs deliberately selected to represent contrasting architectural patterns: one containing substantial tubular and villous components and the other displaying predominantly villous architecture with limited tubular structures. Reanalysis of six CosMx TVA samples enabled us to examine regional epithelial states, stromal and immune niches, and candidate intercellular signaling programs.

We next asked whether the same remodeling was reflected across lesions. In the INCISE cohort of 909 TVAs^31^, matched whole-slide H&E images, bulk transcriptomic profiles and clinical follow-up, together with somatic mutation data available for 359 lesions, allowed regional and whole-lesion villous architecture to be related to epithelial programs, nuclear organization, genotype, dysplasia and metachronous outcomes (Figure S1A; Table S1). An additional 420 TAs from the same cohort, profiled using the same bulk transcriptomic platform, were included as a reference for transcriptional comparisons between TA and TVA. Together, these datasets linked epithelial states to local tissue architecture and population-scale histological variation.

### TVA contains coexisting WNT/stem-like and regenerative epithelial states

To compare TVA with TA and colorectal cancer, we aggregated epithelial single-cell transcriptomes into pseudobulk profiles and applied GOTFlow, a recently developed method described by Wright et al.^35^, to normal colon, TA, TVA and colorectal cancer epithelial populations classified as iCMS2 or iCMS3 according to the intrinsic consensus molecular subtype classification of Joanito et al.^36^.

At the gene level, the predefined TA-to-TVA transition had a mean bootstrap support of 0.79, indicating a preference for this route over the permitted TA-to-iCMS2 (0.16) and TA-to-iCMS3 (0.05) routes within the specified graph. TVA showed comparable support for its two permitted tumor-directed routes, toward iCMS2 (0.51) and iCMS3 (0.49) (Figure 1A,B). Along the inferred TA-to-TVA transition, colonic identity and canonical stem-associated genes, including CDX2, SATB2, LGR5, SMOC2 and RGMB, showed reduced expression. In contrast, genes associated with secretory or metaplastic differentiation, regenerative responses and tissue remodeling increased, including MUC5AC, KRT20, MSLN, ANXA1, TACSTD2, PLAUR, MMP7, IL33, KRT7, LAMC2 and COL17A1 (Figure 1B; Table S2).

**Figure 1.**
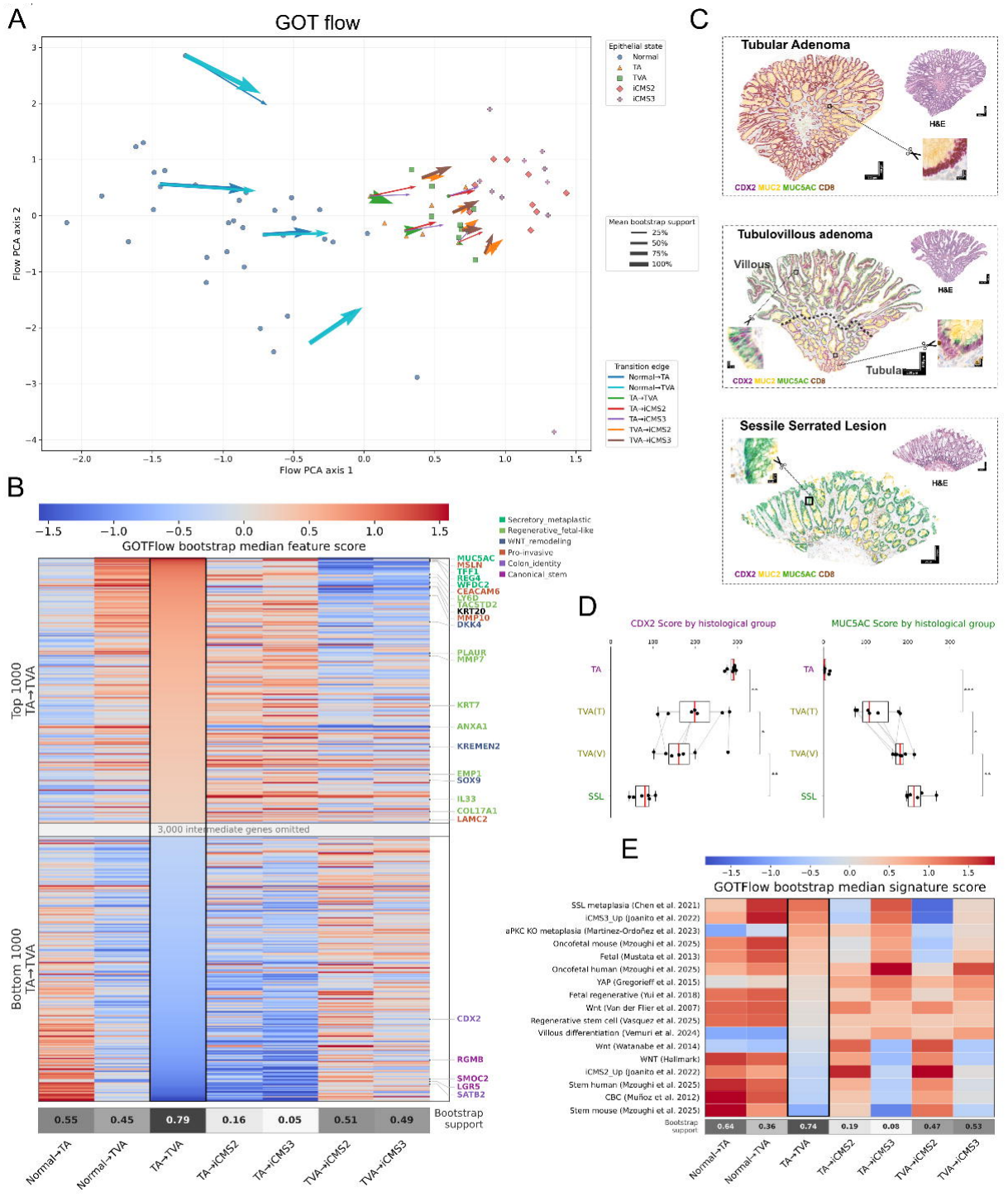
TVA combines WNT/stem and regenerative epithelial programs. **(A)** GOTFlow analysis of epithelial pseudobulk profiles across normal colon, TA, TVA, iCMS2 and iCMS3 colorectal cancers. The directed transition graph was specified a priori. Points represent individual donors in the flow PCA space, and arrows show donor-specific displacements along the permitted transitions. Arrow color indicates the transition, while arrow width represents donor-level bootstrap support, defined as the proportion of valid bootstrap fits in which the corresponding destination was preferred for that donor. **(B)** Visualization of gene-level GOTFlow feature scores across the normal–TA–TVA–tumor continuum. The heatmap shows bootstrap median feature scores across the permitted transitions for the 1,000 most positive and 1,000 most negative genes selected based on their TA-to-TVA transition scores; 3,000 intermediate genes are omitted. Color indicates the direction and relative magnitude of the feature score. The row below the heatmap shows the mean bootstrap support for each transition, calculated as the mean proportion of resampled source donors preferring that destination across valid bootstrap replicates. Selected genes are annotated and colored according to their associated epithelial programs. **(C)** Representative multiplex immunohistochemistry and H&E images of TA, TVA and SSL. Scale bars, as indicated. **(D)** Quantification of epithelial CDX2 and MUC5AC H-scores across TA, TVA tubular regions [TVA(T)], TVA villous regions [TVA(V)] and SSL (8 TA, 7 TVA and 6 SSL lesions). H-scores represent the mean of two pathologist assessments for each region. Interobserver agreement is shown in Figure S1H. Box plots show the median and interquartile range, with individual regions overlaid. Gray lines connect paired tubular and villous regions from the same TVA. Independent groups were compared using two-sided Mann–Whitney U tests and paired TVA regions using two-sided Wilcoxon signed-rank tests. P values were adjusted using the Benjamini–Hochberg method across six comparisons per marker. MUC2 and CD8 were included for additional tissue context but were not quantitatively analyzed. Individual CDX2 and MUC5AC H-scores from both pathologist assessments are provided in Table S1. **(E)** Visualization of signature-level GOTFlow feature scores using the same predefined transition graph. The heatmap shows the bootstrap median signature-level feature scores across the permitted transitions. Color indicates the direction and relative magnitude of the feature score. The row below the heatmap shows the mean bootstrap support for each transition, calculated as the mean proportion of resampled source donors preferring that destination across valid bootstrap replicates.

Hotspot-derived epithelial co-expression modules revealed the same balance of programs. The stem-associated module (M15) was already higher in TA than in normal epithelium and remained prominent in TVA, whereas the EMT/plasticity module (M19) increased further in TVA and showed its highest activity in iCMS3 tumors (Figure S1B–E; Table S2). Module-level GOTFlow analysis further showed a modest attenuation of the stem module (M15) and increased secretory/metaplastic (M09) and EMT/plasticity modules (M19) along the TA-to-TVA transition, with M19 also increasing along transitions toward iCMS3 (Figure S1F).

We assessed this mixed transcriptional phenotype directly in tissue. Previous studies have linked conventional adenomas to retained intestinal lineage programs and serrated lesions to stronger gastric/metaplastic differentiation^7^. Based on this, we compared CDX2, a key regulator of intestinal identity^22^, and MUC5AC, a gastric-type mucin associated with metaplastic and serrated epithelial differentiation^25,28,37^ across TA, TVA and sessile serrated lesion (SSL) using multiplex immunohistochemistry. TA showed strong and relatively uniform CDX2 expression with little MUC5AC, whereas SSL showed high MUC5AC together with substantially lower CDX2 expression (Figure 1C; Figure S1G). TVA showed a mixed pattern. MUC5AC was already elevated in TVA tubular regions compared with TA (median H-score 109.0 versus 2.3; FDR = 0.0009), with a further increase in paired villous regions (median 182.0; FDR = 0.031). Conversely, CDX2 decreased from TVA tubular to villous regions (median 199.0 versus 161.5; FDR = 0.047), while remaining higher than in SSL (median 81.3; FDR = 0.0038; Figure 1C,D). Thus, TVA acquired metaplastic features even in tubular regions, without completely losing intestinal lineage identity.

We further examined the TA-to-TVA transcriptional transition at the pathway level using signature-level GOTFlow and a curated set of literature-derived signatures spanning fetal/regenerative, oncofetal, YAP-associated, metaplastic, iCMS, stem/CBC, WNT and intestinal villus differentiation programs^7,36,38–47^ (Table S2). The TA-to-TVA transition had a mean bootstrap support of 0.74, again indicating a preference for this route among the predefined outgoing transitions from TA (Figure 1E). Regenerative, fetal, oncofetal, YAP-associated, metaplastic and iCMS3-related programs generally showed positive changes along the TA-to-TVA transition, whereas WNT/stem-associated programs were relatively attenuated but remained present. The aPKC (atypical protein kinase C)-deficiency-associated metaplastic signature^42^ showed a non-monotonic pattern, decreasing from normal to TA and increasing from TA to TVA, with a slightly negative change along the directly inferred normal-to-TVA transition (Figure 1E). The intestinal villus differentiation program^47^, derived from normal small-intestinal crypt–villus differentiation, showed a negative change from normal epithelium to TVA but little change from TA to TVA (Figure 1E). Thus, adenomatous villous morphology was not accompanied by a corresponding increase in the normal intestinal villus differentiation program.

### Single-cell profiling identifies epithelial and microenvironmental remodeling in TVA

Single-cell analysis resolved the epithelial populations underlying these programs. Within the polyp epithelial compartment, we identified nine states, including stem-like, proliferative, regenerative, enterocyte-like, goblet-like, Paneth-like and tuft-like populations (Figure 2A,B). P_E1_stem_like cells expressed canonical intestinal stem-associated genes, including LGR5, ASCL2, RGMB and SMOC2. By contrast, P_E3_regenerative and P_E6_regenerative cells expressed higher levels of ANXA1, MMP7, MSLN, EMP1, DUOX2/DUOXA2, IL33 and MUC5AC, consistent with a regenerative epithelial phenotype with fetal/metaplastic and stress-remodeling features. These two regenerative states showed distinct differentiation features, with P_E3 retaining more absorptive characteristics and P_E6 exhibiting a more prominent secretory profile (Figure 2B). ANXA1 is a recurrent marker of injury-induced regenerative/revival epithelial states, whereas MUC5AC is associated with gastric and fetal-metaplastic differentiation. DUOX2/DUOXA2 have been linked to inflammation-induced epithelial ROS production, and EMP1 to relapse-competent epithelial populations in established colorectal cancer^38,43,48–51^. CDX2 expression was nevertheless retained in most regenerative cells. When the epithelial populations were placed along a CDX2-to-MUC5AC axis, the regenerative and goblet-like populations shifted toward MUC5AC but remained distinct from a complete loss of CDX2-associated identity (Figure S2A). At the donor level, TVA showed a significantly greater shift toward MUC5AC than TA (Figure S2A). This mirrored the mixed CDX2/MUC5AC phenotype in TVA tissue.

**Figure 2.**
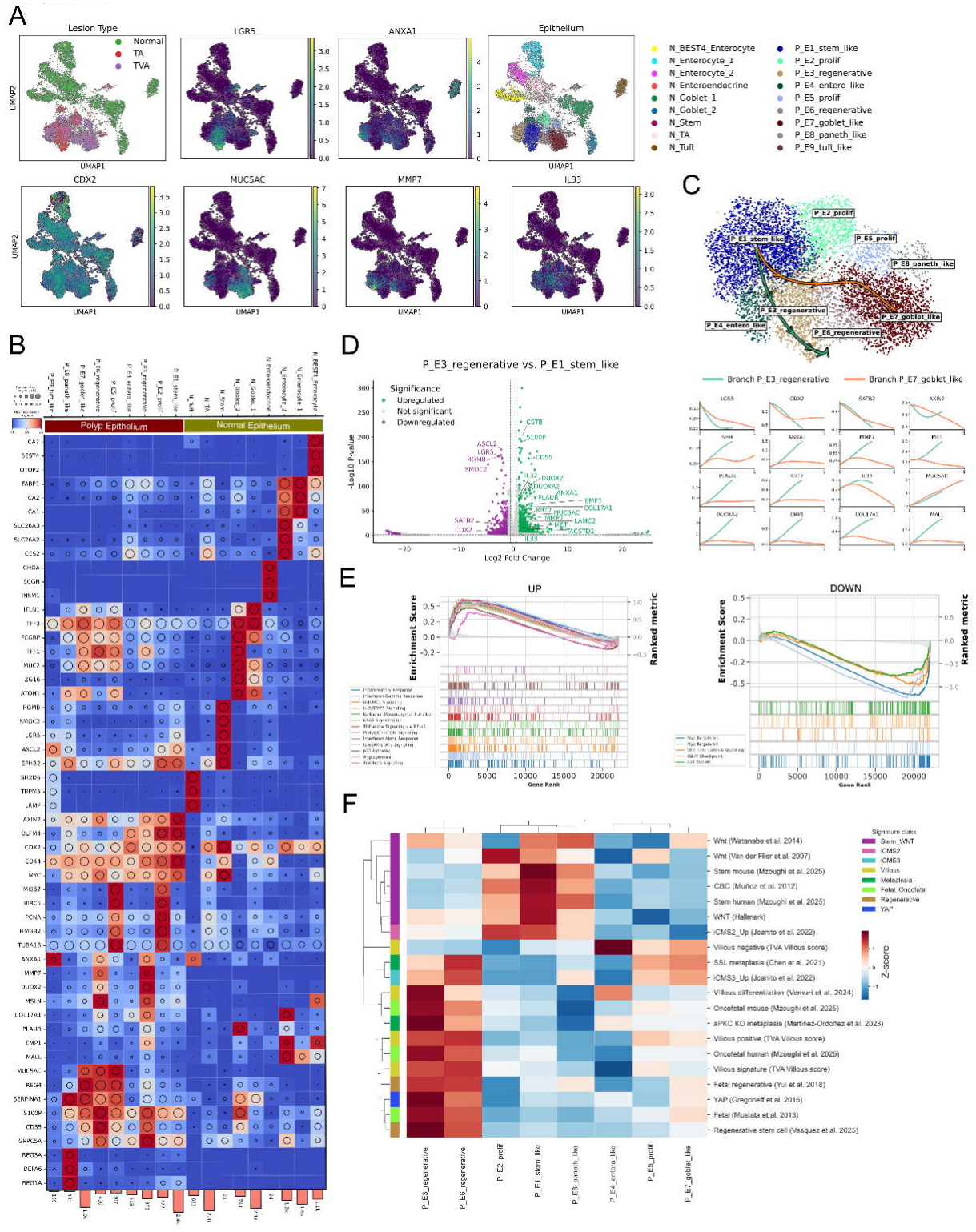
Single-cell characterization of epithelial states in colorectal polyps. **(A)** UMAP of epithelial cells from normal colon, TA and TVA, colored by epithelial state. Additional panels show the expression of LGR5, ANXA1, CDX2, MUC5AC, MMP7 and IL33. **(B)** Expression of representative marker genes across epithelial populations from normal colon and colorectal polyps. Dot size indicates the fraction of cells expressing each gene, and color indicates mean scaled expression. Numbers below the columns indicate the number of cells in each population. **(C)** Palantir trajectory analysis of polyp epithelial cells projected onto the UMAP embedding. The trajectory was rooted in a high-LGR5 cell within P_E1_stem_like, with major inferred branches extending toward P_E3_regenerative and P_E7_goblet_like states. Representative gene-expression dynamics are shown along both branches. Curves show branch-specific trends derived from MAGIC-imputed expression values along Palantir pseudotime. **(D)** Differential gene expression between P_E3_regenerative and P_E1_stem_like cells; positive log_₂_ fold changes indicate higher expression in P_E3_regenerative cells. (E) Preranked gene set enrichment analysis based on the comparison from **panel D**; positive enrichment indicates pathways enriched in P_E3_regenerative and negative enrichment indicates pathways enriched in P_E1_stem_like. **(F)** Transcriptional signature activity across polyp epithelial states. Mean signature scores for each epithelial state are shown after row-wise z-score scaling.

The relative abundance of these epithelial states differed between TA and TVA. At the donor level, TVA showed higher representation of several proliferative, regenerative and goblet-like populations, including P_E3_regenerative, P_E5_prolif, P_E6_regenerative and P_E7_goblet_like. In contrast, P_E1_stem_like, P_E4_enterocyte_like and P_E8_Paneth_like cells were relatively more abundant in TA (Figure S2B).

Palantir analysis further explored relationships among polyp epithelial states. P_E1_stem_like cells were used as the starting state, and the inferred trajectories extended toward P_E3_regenerative and P_E7_goblet_like states (Figure 2C). Along the branch toward P_E3_regenerative, LGR5, CDX2 and SATB2 decreased, while ANXA1, MMP7 and other injury- and remodeling-associated genes increased. Regenerative, fetal, oncofetal, YAP and iCMS3-related programs also increased along this branch, whereas WNT/stem-associated activity was reduced but remained detectable^36,38,43,48^ (Figure 2C; Figure S2E). The second branch toward P_E7_goblet_like also gained MUC5AC but showed a stronger shift toward secretory differentiation (Figure 2C; Figure S2E), showing that MUC5AC alone did not distinguish regenerative from secretory remodeling.

Differential expression separated P_E3_regenerative from P_E1_stem_like. P_E3_regenerative cells showed increased expression of ANXA1, MMP7, IL33, EMP1, PLAUR, LAMC2, DUOX2/DUOXA2 and other remodeling-associated genes, together with enrichment of inflammatory response, TGF-β, TNF–NF-κB and IL6–JAK–STAT3 pathways. Gene sets related to complement, interferon-γ and neutrophil-associated responses were strongly enriched, together with hypoxia- and glycolysis-related programs, indicating a broader injury-response and metabolic remodeling program (Figure 2D,E; Table S2). Apical-junction and tight-junction programs were also enriched in P_E3_regenerative relative to P_E1_stem_like (Table S2).

Regulon analysis identified corresponding regulatory differences: stem-like populations were enriched for SOX4-, MYC-, MYB- and HMGA1-associated activity, whereas regenerative populations showed higher ETV4-, TEAD4-, STAT1- and IRF1-associated activity (Figure S2C,D). The increased TEAD activity was consistent with YAP/TEAD-dependent regenerative reprogramming described during intestinal repair^38,52^. Consistently, state-level signature analysis showed stronger WNT, stem and iCMS2-related programs in P_E1_stem_like, whereas P_E3_regenerative and P_E6_regenerative were enriched for fetal, regenerative, YAP-associated, oncofetal, metaplastic and iCMS3-related programs (Figure 2F). The aPKC-deficiency-associated metaplastic signature also showed highest activity in P_E3_regenerative (Figure 2F).

An external colorectal polyp reference^7^ supported these epithelial-state assignments. P_E1_stem_like showed the strongest similarity to conventional adenoma-specific cells (ASC), whereas P_E3_regenerative and P_E6_regenerative showed greater similarity to serrated-specific cells (SSC) while retaining weaker ASC-associated features (Figure S2F). Projection of a transcriptional program derived from published APC and APC+KRAS mouse epithelial samples onto human polyp epithelial states showed the highest APC+KRAS-associated scores in P_E3_regenerative and P_E6_regenerative, whereas P_E1_stem_like and several differentiated epithelial states showed lower scores (Figure S2G,H).

We examined the relationship between polyp regenerative states and tumor epithelium within a shared transcriptional landscape (Figure S3A,B). P_E3_regenerative and P_E6_regenerative were transcriptionally closer to tumor epithelial populations than P_E1_stem_like and several differentiated polyp states, and shared stronger fetal/regenerative, YAP-associated, iCMS3-related and EMT/plasticity programs with regenerative tumor populations (Figure S3C). In the independent GSE39582 cohort, higher estimated abundance of T_E3_regenerative was associated with poorer relapse-free survival in univariable Cox regression (HR = 1.26, 95% CI 1.03–1.52; P = 0.021; Figure S3D). Together, these findings show that regenerative states in premalignant polyps share transcriptional features with tumor-associated states, although the prognostic association observed in established CRC cannot be directly extrapolated to TVA.

We also examined the microenvironment accompanying these epithelial states. Single-cell annotation identified distinct stromal, myeloid, T-cell and B-cell populations across normal colon, TA, TVA and tumor samples (Figure S3E–H). Analysis of the non-epithelial compartment across these lesion types identified six microenvironmental ecotypes with distinct stage distributions, with inflammatory fibroblast- and myeloid-rich ecotypes 5 and 6 being more prominent in TVA and tumor than in normal tissue, although their relative ecotype proportions remained distinct between TVA and tumor (Figure S3I; Table S2). We compared fibroblast populations between TA and TVA (Figure S4A). F3+ fibroblasts were prominent in both lesion types, but their transcriptional state differed. TVA-associated F3+ fibroblasts expressed higher levels of CTHRC1, INHBA, WNT5A, LOXL2, THBS1 and other genes involved in extracellular matrix organization and tissue remodeling (Figure S4B). Gene set enrichment analysis also showed increased inflammatory and remodeling-related activity in TVA-associated F3+ fibroblasts.

CellChat further identified changes in inferred intercellular communication. Compared with TA, TVA exhibited higher inferred communication activity across multiple signaling pathways connecting epithelial, stromal, and myeloid populations. These included non-canonical WNT, HGF–MET, TGF-β-related and EGF-family signaling, as well as inflammatory and remodeling-associated pathways involving SPP1–CD44/integrins, IL6–IL6R/IL6ST, APOE–TREM2 and PLAU–PLAUR interactions (Figure S4C-E).

### Spatial organization of epithelial states and the local microenvironment along the tubular–villous axis

We mapped these epithelial programs in tissue using Xenium spatial transcriptomic profiles from normal colon, TA and two TVAs with different proportions of villous architecture. We examined epithelial transcriptional patterns along an anatomical axis defined by the distance from the muscularis mucosae (Figure 3A). Representative regions with well-preserved tissue morphology were selected to compare gene expression across normal crypts, adenomatous glands and villous structures. In normal colon, LGR5 and SMOC2 expression was concentrated toward the crypt base^44^, whereas differentiated epithelial markers, including KRT20, showed higher expression toward the surface. In contrast, several genes associated with regenerative remodeling, including ANXA1, MMP7 and DUOX2, showed little expression. In TA, LGR5, SMOC2 and AXIN2 expression extended over a broader range of the epithelial axis, approaching the luminal surface, whereas genes associated with differentiation and regenerative remodeling, including EMP1, ANXA1, MMP7 and PLAUR, were mainly expressed toward the luminal end (Figure 3A; Figure S5A).

**Figure 3.**
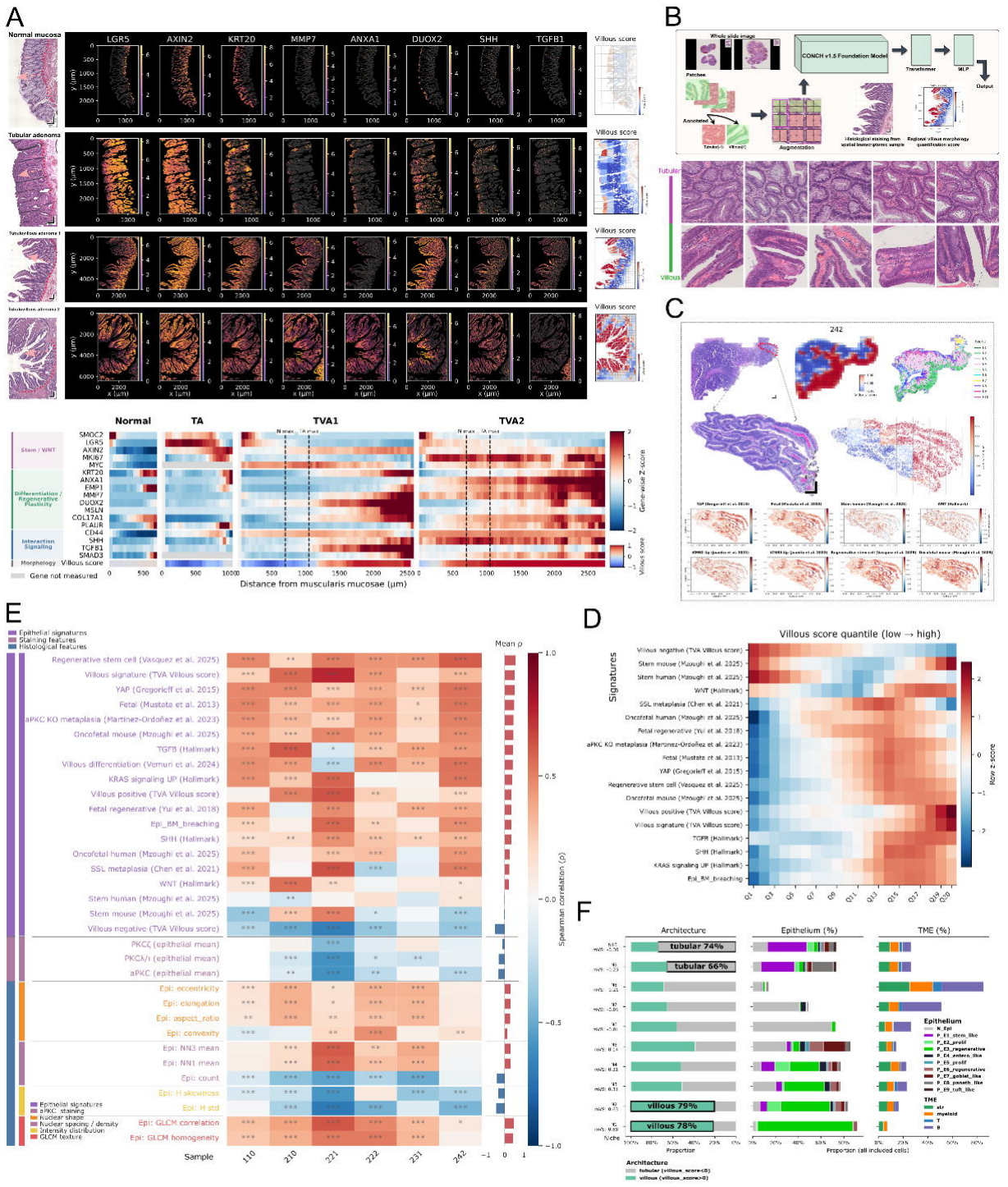
Spatial organization of epithelial states and the local microenvironment along the tubular–villous axis. Xenium data in (**A**) were newly generated in this study (one normal colon, one TA and two TVAs). The six whole-transcriptome CosMx TVA datasets used in (**C–F**) were obtained from Crowell et al.^34^ and reanalyzed here. **(A)** Spatial organization of epithelial transcriptional programs along the distance from the muscularis mucosae in Xenium sections of normal colon, TA and two TVAs (TVA1 and TVA2). **Top**, representative regions of interest (ROIs) selected for well-preserved tissue morphology and characteristic histological architecture. Corresponding H&E images, spatial expression of selected epithelial genes (LGR5, AXIN2, KRT20, MMP7, ANXA1, DUOX2, SHH and TGFB1), and H&E-derived regional villous-score maps are shown. Gene expression is displayed as normalized expression, and regional villous scores range from tubular-like (negative, blue) to villous-like (positive, red) architecture. Scale bars, as indicated. **Bottom**, spatial expression gradients of selected epithelial genes within the corresponding ROIs, grouped into stem/WNT, differentiation/regenerative plasticity and signaling-related programs. Gene expression was averaged within consecutive 50-μm distance bins and displayed as gene-wise Z-scores across samples. The bottom row shows the mean H&E-derived regional villous score within each distance bin, ranging from tubular-like (negative) to villous-like (positive) architecture. Gray indicates genes not included in the corresponding Xenium panel as indicated. Dashed vertical lines mark the maximum analyzed distances in normal colon and TA. **(B) Top**, workflow for regional quantification of tubular and villous architecture using a supervised patch-level model trained on expert-annotated TVA H&E regions. Each patch was assigned a continuous villous score. Negative scores indicate more tubular-like architecture, scores near zero indicate neutral or non-informative tissue, and positive scores indicate more villous-like architecture. **Bottom**, representative H&E patches across the regional villous-score range, illustrating the transition from tubular-like to villous-like architecture. **(C)** Spatial organization of villous architecture, spatial niches and epithelial transcriptional programs in a representative TVA CosMx section. **Top**, regional villous scores and spatial niches. **Bottom**, enlarged region of interest showing H&E morphology, villous scores and the spatial distributions of selected transcriptional signatures. Scale bar, 300 μm. **(D)** Transcriptional signature dynamics across increasing regional villous score in six TVA CosMx samples, including epithelial-state, BM breaching-associated and signaling-related programs. Histologically normal regions were excluded before the analyses. Values represent row-wise z-scored mean patch-level signature scores across villous-score bins. **(E)** Associations between regional villous score and epithelial transcriptional signatures, aPKC-family protein staining and H&E-derived nuclear features across six TVA CosMx samples. Heatmap colors indicate within-sample Spearman correlation coefficients (ρ), with positive values indicating higher feature values toward villous regions and negative values toward tubular regions. Histologically normal regions were excluded before these analyses. Features are grouped by category, as indicated by the left annotation bars. Bars on the right show the mean correlation coefficient across samples. Asterisks indicate Benjamini–Hochberg-adjusted P values within each sample. **(F)** Epithelial and microenvironmental composition across cell-neighborhood-derived spatial niches, ordered by mean regional villous score (mVS). Cell identities were inferred by reference-based deconvolution and reflect transcriptional state assignments rather than histological classification. **Left**, relative tubular and villous architecture within each niche. Tubular and villous architecture were defined as patch-level villous scores <0 and >0, respectively. **Middle**, epithelial-state composition. **Right**, stromal and immune composition.

Both TVAs showed epithelial remodeling, although their spatial patterns differed. In TVA1, which contained tubular structures near the base and villous components toward the surface, LGR5 remained relatively enriched in the basal tubular region, whereas KRT20, MMP7, DUOX2, MSLN and COL17A1 increased toward regions farther from the muscularis mucosae. ANXA1 and EMP1 showed more limited increases toward the luminal end. SHH and TGFB1 were also more prominent in selected regions farther from the muscularis mucosae. In contrast, TVA2, which was predominantly villous, showed a broader distribution of ANXA1, PLAUR, MMP7, EMP1 and COL17A1 along the tissue axis. MKI67 and SHH expression were also detected across a wider range of tissue depths (Figure 3A). SMAD3 expression was also more prominent in TVA2 and extended across much of the epithelial axis, consistent with the broader distribution of signaling-related features in this lesion. Additional spatial maps of SMOC2, COL17A1, EMP1, MSLN, PLAUR and CD44 further illustrated differences in epithelial organization between normal colon, TA and the two TVAs (Figure S5A). Despite this heterogeneity, regenerative and remodeling-associated epithelial features were redistributed along villous architecture in both lesions.

Stromal and myeloid-associated expression also varied along the tissue axis. In normal colon, crypt-associated WNT regulators, including GREM1, RSPO3 and WNT2B, together with subepithelial stromal markers, showed relatively restricted distributions along the crypt axis. In TA, WNT5A, F3 and selected BMP-related genes were more prominent toward regions farther from the muscularis mucosae, while inflammatory genes, including IL1B and IL6, also increased toward the luminal side (Figure S5B). Both TVAs showed more extensive stromal transcriptional remodeling, although their spatial patterns differed. In TVA1, BMP5, BMP7 and WNT5A increased along the tissue axis and were more prominent in regions farther from the muscularis mucosae, together with changes in F3 and selected inflammatory signals. In contrast, TVA2 showed broader expression of fibroblast remodeling-associated genes, including F3, WNT5A, INHBA, MMP1, MMP14 and PLAU, accompanied by increased myeloid inflammatory markers such as SPP1, IL1B and IL6 (Figure S5B). These stromal and inflammatory patterns spatially coincided with regenerative epithelial features in both TVAs.

To link transcriptional variation directly to tissue architecture, we developed a supervised patch-level model using expert-annotated tubular and villous regions from TVA H&E sections. The model assigned each tissue patch a continuous architectural score, with lower values indicating more tubular-like morphology and higher values indicating more villous-like morphology (Figure 3B). Representative patches across the score range showed a gradual transition from compact glandular structures to elongated epithelial projections with increasing architectural complexity (Figure 3B). Across representative TVA sections, the model captured substantial regional heterogeneity, with tubular- and villous-like areas present within individual lesions and considerable variation between lesions (Figure S5C). The resulting score linked local architecture to epithelial microenvironmental features.

When mapped back to the Xenium sections, the regional villous scores showed increasing villous architecture along the tissue axis in the two TVAs, although the spatial patterns differed between samples (Figure 3A). Regions with higher villous scores generally coincided with greater expression of regenerative- and remodeling-associated epithelial genes, together with selected stromal and inflammatory signals (Figure 3A; Figure S5B).

We tested the reproducibility of these patterns using previously published whole-transcriptome CosMx data from six TVAs^34^ (Table S1). The INCISE TVA-trained regional scoring model showed good discrimination between pathologist-annotated tubular and villous regions in the independent CosMx-matched H&E sections (pooled patch-level AUC = 0.891; Figure S5D). In a representative TVA section, the patch-level architectural score showed marked regional variation, with tubular and villous areas present within the same tissue (Figure 3C). Consistently, transcriptional signature mapping showed a spatial shift from WNT/stem and iCMS2 programs in lower-scoring tubular regions toward YAP, fetal, regenerative, iCMS3 and oncofetal programs in higher-scoring villous regions (Figure 3C).

Across all six CosMx TVAs, patch-level signatures varied systematically with increasing villous score. Stem-associated programs were generally stronger toward lower-scoring tubular regions, whereas WNT-associated activity showed more variable patterns. Regenerative, fetal, YAP-associated, oncofetal, metaplastic and iCMS3-related programs increased toward the more villous end (Figure 3D). A basement membrane (BM) breaching-associated epithelial signature, together with TGF-β and Hedgehog signaling programs, also showed increased activity toward higher villous scores (Figure 3D). Individual genes showed related patterns, with intestinal identity and stem-associated markers generally enriched toward the tubular end and regenerative or remodeling-associated genes more prominent in higher-scoring villous regions (Figure S5E). Although these changes varied in magnitude across lesions, within-sample correlations between villous score and epithelial transcriptional signatures supported the same overall relationship (Figure 3E). RNAscope analysis provided additional tissue-level support, with LGR5 transcripts preferentially detected in lower tubular regions and ANXA1 in upper villous epithelium (Figure S5F).

Regional villous architecture was also associated with epithelial aPKC-family protein staining and H&E-derived morphometry (Figure 3E). The aPKC-deficiency-associated metaplastic signature showed significant positive correlations with regional villous score across all six CosMx samples (Figure 3D,E). At the protein level, aPKC staining was negatively correlated with villous score across the five evaluable samples (median Spearman ρ = −0.264, range −0.597 to −0.004), while PKCλ/ι showed weaker negative correlations (median ρ = −0.180, range −0.600 to −0.066). PKCζ showed no clear association (Figure 3E; Figure S5G). These findings linked regional villous architecture to reduced epithelial aPKC-associated staining and enrichment of an aPKC-deficiency-associated metaplastic program. Several epithelial nuclear features also showed consistent associations with villous architecture. Nuclear eccentricity, elongation and aspect ratio were positively correlated with villous score in most samples, indicating more elongated nuclei in villous regions. Higher villous scores were also associated with increased nearest-neighbor distances and reduced epithelial cell counts, suggesting changes in epithelial packing and local cell density. In addition, nuclear texture features, including gray-level co-occurrence matrix (GLCM) correlation and homogeneity, showed positive associations, whereas variation and skewness of hematoxylin intensity decreased (Figure 3E). These associations prompted a systematic analysis of nuclear morphology in the larger TVA cohort.

We next resolved the cellular environments associated with these epithelial states. Spatial niches were identified based on the cellular composition of neighborhoods within 50 μm, with all epithelial subtypes grouped into a single category and non-epithelial cell types retaining their original annotations. This analysis identified ten recurrent niches across the spatial samples (Figure 3C; Figure S6A). We ordered niches by mean villous score to compare their cellular composition along the architectural axis. Niches N1–N5 showed positive mean villous scores and were therefore classified as villous-associated environments, whereas N9 and N10 had negative mean scores and were classified as tubular-associated environments. N8 was predominantly associated with basal stromal regions, while N6 and N7 were mainly localized to the upper and lower regions of normal crypts, respectively. Spatial deconvolution using our annotated scRNA-seq dataset as the reference showed that stem-like epithelial states were enriched in tubular-associated niches, particularly N9 and N10, whereas regenerative populations, particularly P_E3_regenerative, increased with villous score in several villous-associated niches, including N1, N2, N3 and N4 (Figure 3F). Epithelial pathway analysis also showed higher inflammatory, stress and remodeling-related activity in these niches, including TNF-α/NF-κB, TGF-β, hypoxia, reactive oxygen species, IL6/JAK/STAT3, epithelial–mesenchymal transition and KRAS-related programs (Figure S6B).

The non-epithelial compartment also changed along the architectural axis. Patch-level expression analysis showed differences in stromal and immune-related genes across increasing villous scores (Figure S5H,I). Myeloid markers, including CD68, SPP1 and IL1B, together with selected inflammatory and extracellular matrix-related genes, increased toward more villous-associated regions. WNT5A, a ligand associated with non-canonical WNT signaling, also increased along this axis. Reference-based spatial deconvolution also showed greater representation of inflammatory and remodeling-associated fibroblast and macrophage populations in several high-villous niches, including F3+ fibroblasts, MMP1+ fibroblasts and MMP+ macrophages (Figure 3F; Figure S6C). Stromal cells in these niches showed differences in inflammatory response, hypoxia, angiogenesis, TGF-β and IL6/JAK/STAT3 pathway activity (Figure S6D). Ecotype signatures (ecotype 5 and ecotype 6) associated with inflammatory fibroblast- and myeloid-rich populations were also enriched in the niches with high villous score (Figure S6E). Thus, regenerative epithelial enrichment coincided with stromal and myeloid remodeling.

COMMOT localized candidate communication pathways to spatial niches. Several showed differential activity across niches ordered along the local architectural axis (Figure S6F). Non-canonical WNT, EGF-family, TGF-β-related, HGF–MET and SPP1 signaling showed higher activity in several niches associated with regenerative epithelium and higher villous scores (N1, N2 and N4). Representative ligand–receptor pairs included WNT5A/WNT11–FZD interactions, EGF-family ligands with EGFR/ERBB receptors, TGFB–TGFBR, HGF–MET and SPP1–CD44 interactions (Figure S6F). Predicted sender and receiver activities varied across cell populations. F3+ and MMP1+ fibroblasts, SPP1+/MMP+ macrophages, inflammatory myeloid populations and epithelial cells showed distinct predicted sender and receiver activities across the selected ligand–receptor interactions. Notably, P_E3_regenerative emerged as a prominent predicted receiver for several EGF-family and TGF-β-related interactions, suggesting potential communication between the remodeled microenvironment and regenerative epithelium (Figure S6G).

Together, Xenium and CosMx revealed recurrent spatial associations between regenerative epithelial states, villous architecture and stromal–myeloid remodeling, with candidate signaling pathways connecting these compartments.

### Regional villous architecture is associated with epithelial nuclear organization

Spatial profiling linked villous architecture to nuclear shape, spacing and texture (Figure 3E). Because nuclear morphology can vary with epithelial state and the local mechanical environment^53,54^, we examined these features systematically on routine H&E sections. To address this at population scale, we applied the regional patch-level villous score to H&E images from the 909-TVA cohort and quantified epithelial nuclear morphology, cell density and spatial organization within the same image patches.

Epithelial nuclear organization varied continuously with regional villous score (Figure 4A; Table S3). To account for correlations among patches from the same patient, we used linear mixed-effects models with patient-specific random intercepts. Inter-nuclear spacing increased toward more villous regions. The mean distance to the three nearest epithelial nuclei showed one of the strongest positive associations with villous score (adjusted β = 0.250, 95% CI 0.248–0.251), with a similar association for the first nearest-neighbor distance (β = 0.217, 95% CI 0.216–0.219). Nuclear size-related features showed the opposite pattern, with smaller nuclear area (β = −0.107, 95% CI −0.108 to −0.105) and shorter minor-axis length (β = −0.210, 95% CI −0.211 to −0.208) toward more villous regions.

**Figure 4.**
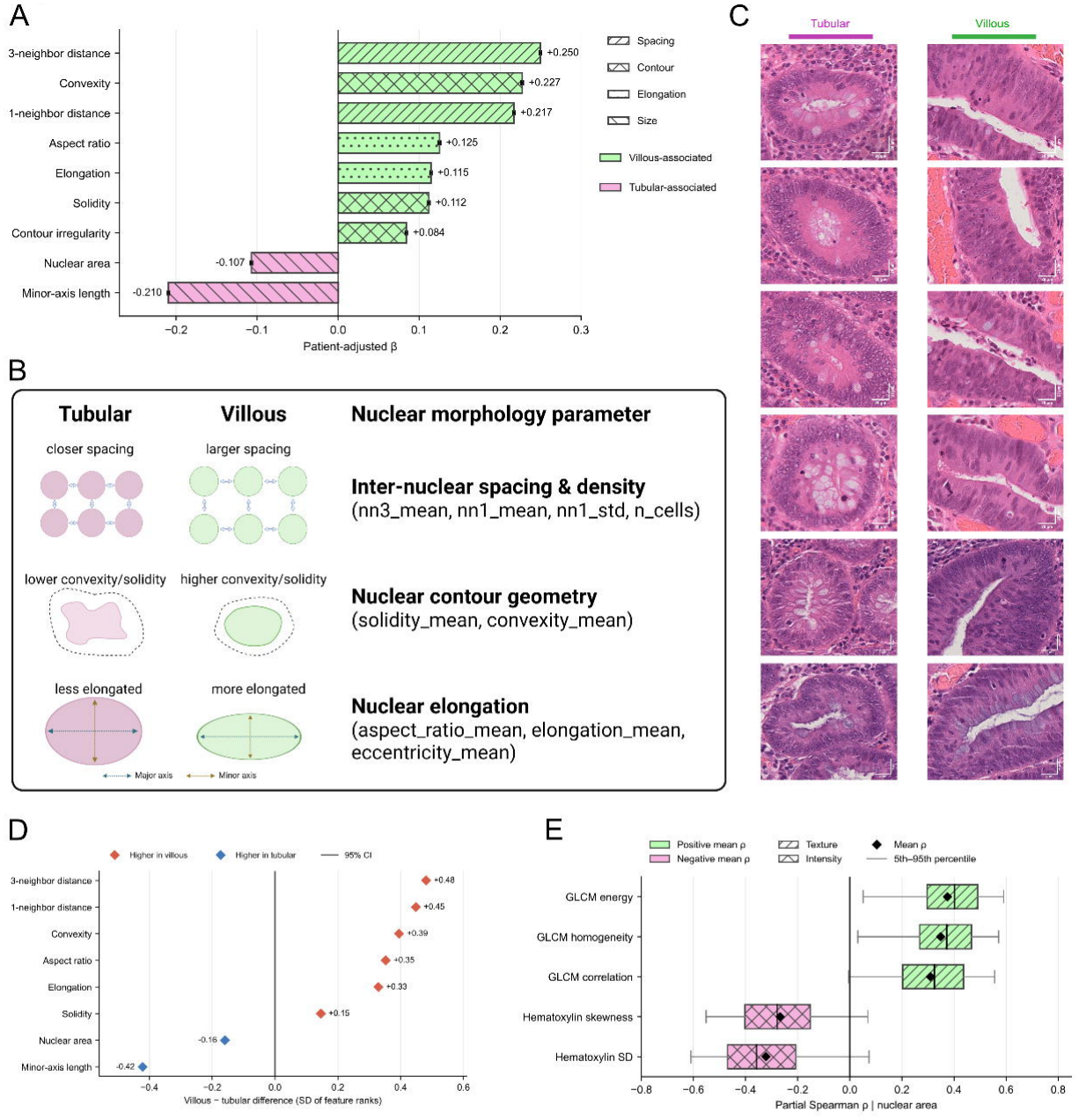
Regional villous architecture is associated with epithelial nuclear organization. **(A)** Associations between regional villous score and representative epithelial nuclear morphology and spatial-organization features. Bars indicate patient-adjusted regression coefficients (β) from linear mixed-effects models with patient-specific random intercepts, with error bars representing 95% confidence intervals. Coefficients describe associations between standardized ranks of villous score and nuclear features. Green and pink indicate positive (villous-associated) and negative (tubular-associated) associations, respectively. Fill patterns distinguish feature groups. **(B)** Schematic summary of major morphological differences along the tubular–villous axis, including inter-nuclear spacing, nuclear contour geometry and nuclear elongation. **(C)** Representative H&E regions illustrating epithelial nuclear morphology in tubular and villous regions. Scale bars, as indicated. **(D)** Comparison of representative nuclear morphology and spatial-organization features between highly tubular (villous score ≤ −0.5) and highly villous (villous score ≥ 0.5) regions. Diamonds indicate patient-adjusted villous-minus-tubular regression coefficients (β), with horizontal error bars representing 95% confidence intervals. Coefficients are expressed in standard deviations of ranked nuclear features. Red and blue indicate higher feature values in villous and tubular regions, respectively. **(E)** Associations between regional villous score and H&E-derived nuclear hematoxylin texture features, assessed using nuclear area-adjusted partial Spearman correlations (ρ) calculated separately within each slide. Box plots show the distributions of correlation coefficients across slides; center lines indicate medians, boxes indicate interquartile ranges, and whiskers extend from the 5th to the 95th percentile. Black diamonds indicate mean correlations. Green and pink indicate positive and negative mean correlations, respectively, while fill patterns distinguish texture and intensity features.

Nuclear shape changed along the same axis. Higher villous scores were associated with increased nuclear convexity (adjusted β = 0.227), solidity (β = 0.112), aspect ratio (β = 0.125) and elongation (β = 0.115) (Figure 4A). Contour irregularity also showed a positive association (β = 0.084), indicating that changes in nuclear contour geometry were not uniform across different shape descriptors. Together, these measurements distinguished nuclear shape changes from altered epithelial packing. These features were summarized into broader measures of epithelial spacing, nuclear contour geometry and nuclear elongation (Figure 4B). Representative H&E regions illustrating these nuclear features are shown in Figure 4C. Results for all quantified nuclear morphology and spatial-organization features are provided in Table S3.

We next compared strongly tubular and strongly villous patches. Patches with villous scores ≤ −0.5 were classified as strongly tubular, whereas patches with scores ≥ 0.5 were classified as strongly villous (Figure 4D). Patient-adjusted comparisons confirmed greater inter-nuclear spacing in villous regions, including the three-neighbor distance (β = 0.481, 95% CI 0.478–0.484), together with increased convexity (β = 0.395, 95% CI 0.392–0.398) and elongation (β = 0.329, 95% CI 0.326–0.333). In contrast, minor-axis length was lower in villous regions (β = −0.421, 95% CI −0.424 to −0.418). These differences were consistent with the continuous associations observed across the regional villous-score axis.

Nuclear hematoxylin texture showed consistent associations with regional villous architecture after adjustment for nuclear area. To reduce the influence of between-slide staining variation, partial Spearman correlations were calculated separately within each slide and summarized across slides (Figure 4E). Increasing villous score was associated with higher gray-level co-occurrence matrix (GLCM) energy (mean partial ρ = 0.375), homogeneity (ρ = 0.349) and correlation (ρ = 0.309). In contrast, hematoxylin intensity variability (SD; mean partial ρ = −0.322) and skewness (ρ = −0.268) decreased toward more villous regions. These associations persisted after accounting for nuclear area, suggesting that nuclear size differences alone did not explain the observed texture variation. The distributions of within-slide correlations and complete results are provided in Figure 4E and Table S3, respectively.

Together, regional villous architecture was associated with coordinated changes in nuclear spacing, size, contour geometry, elongation and hematoxylin texture, with texture associations persisting after adjustment for nuclear area.

### Lesion-level variation in villous architecture tracks epithelial state remodeling across TVAs

We next tested whether the regional epithelial-state patterns were evident across whole lesions using matched H&E images and bulk transcriptomes from the INCISE cohort.

In contrast to the supervised regional model, which was trained using pathologist-annotated tubular and villous areas, we applied TITAN, a multimodal whole-slide foundation model that aligns slide-level image representations with the textual descriptions of tubular and villous morphology (Figure 5A). For each lesion, the relative alignment with the two text descriptions was used to derive a continuous whole-lesion villous score. Higher scores indicated greater similarity to villous architecture, whereas lower scores indicated greater retention of tubular features. We scored all 909 TVAs. Scores showed a continuous distribution across the cohort (mean = 0.5001, SD = 0.0088; range, 0.458–0.524), and pathologist-reviewed representative lesions showed a gradual increase in villous content and architectural complexity across the score range (Figure 5B; Table S1). Corresponding patch-level score maps also illustrated substantial intralesional heterogeneity and suggested a progressive change in regional composition, with higher whole-lesion scores showing a greater contribution of high-villous patches and fewer low-scoring tubular regions. To further validate the TITAN-derived score, villous proportions were assessed in 100 randomly selected TVAs. TITAN scores correlated positively with the mean pathologist-estimated villous proportion (Spearman ρ = 0.747, 95% CI 0.629– 0.831; Figure S7A; Table S1).

**Figure 5.**
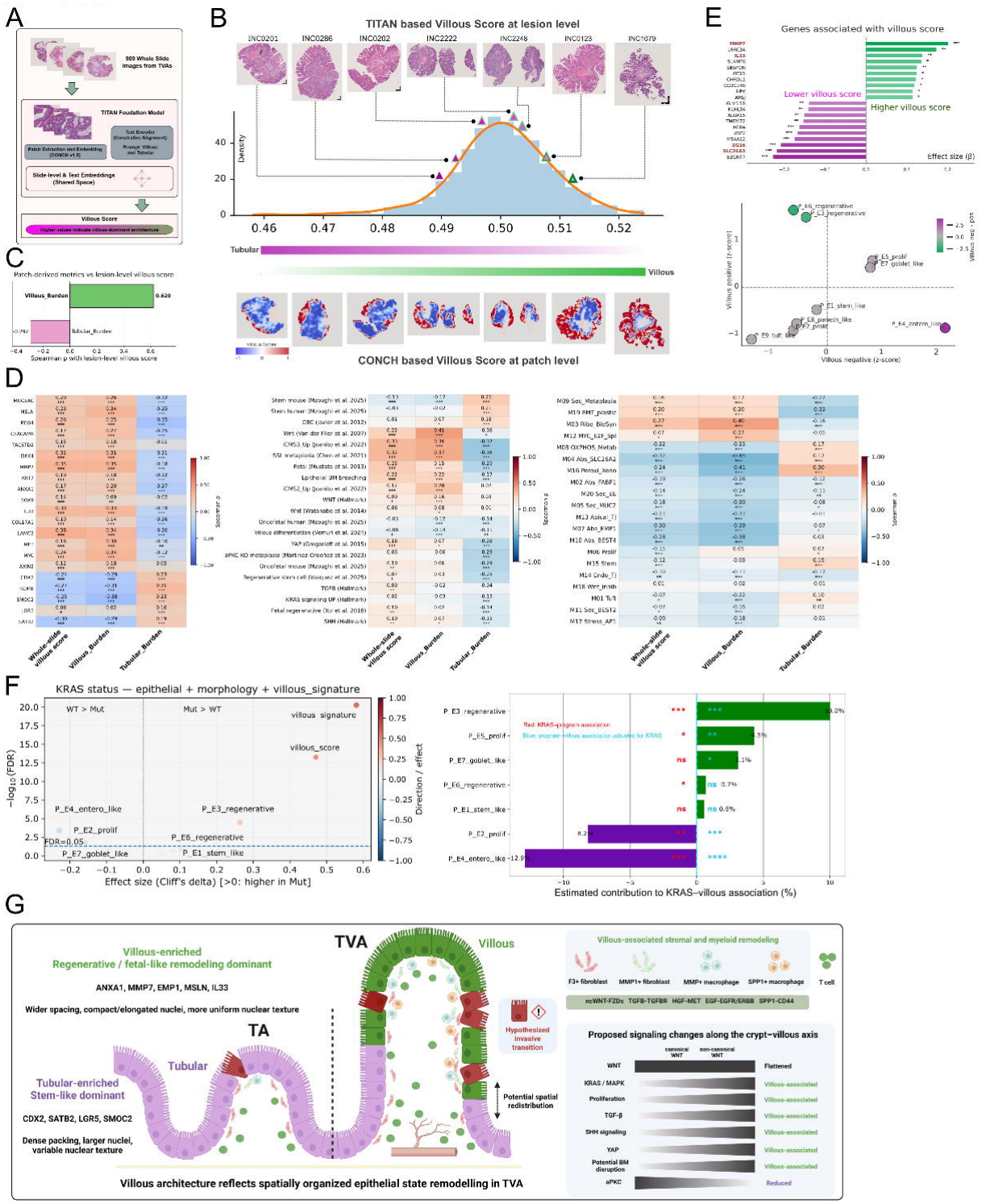
Whole-lesion villous architecture tracks epithelial state remodeling across TVAs. **(A)** Workflow for quantifying whole-lesion villous architecture from H&E-stained whole-slide images. Each lesion was assigned a continuous villous score based on its relative alignment with text representations of tubular and villous morphology. **(B)** Distribution of TITAN-derived whole-lesion villous scores across 909 TVAs. The score reflects relative similarity to villous versus tubular morphology rather than the proportion of villous tissue; a one-SD increase corresponds to approximately 0.0088 score units. Representative pathologist-reviewed lesions spanning the score range are shown above, with corresponding CONCH-derived patch-level villous score maps below. Patch scores range from tubular-like (blue) to villous-like (red). Dashed lines indicate the position of each representative lesion within the whole-lesion score distribution. Scale bars, as indicated. **(C)** Correlations between regional patch-derived architectural burden measures and whole-lesion villous score. Bars indicate Spearman correlation coefficients (ρ). **(D)** Associations between bulk transcriptional features related to epithelial programs and quantitative villous architecture. **Left**, Spearman correlations of selected epithelial genes with whole-lesion villous score, patch-derived villous burden and tubular burden. **Middle**, correlations for selected epithelial signatures scored by ssGSEA. **Right**, correlations for Hotspot modules scored by mean standardized gene expression. Values indicate Spearman correlation coefficients (ρ). **(E) Top**, villous-associated candidate genes identified by ElasticNet in the training set and further selected based on univariable associations with villous score in the initially held-out test set (FDR < 0.05). Bars indicate regression coefficients (β) estimated in this test set. Positive coefficients indicate association with higher villous score and negative coefficients with lower villous score. **Bottom**, projection of villous-positive and villous-negative transcriptional programs onto single-cell polyp epithelial states. Points represent epithelial-state centroids; axes show mean z-scored villous-positive and villous-negative program activity. Color indicates the composite villous transcriptional signature, calculated as the villous-positive score minus the villous-negative score. **(F) Left**, associations between KRAS mutation status and epithelial, morphological and related transcriptional features; effect sizes are shown as Cliff’s delta. Positive Cliff’s delta values indicate higher values in KRAS-mutant lesions, and the horizontal dashed line indicates FDR = 0.05. **Right**, mediation-style analysis of epithelial-state associations with the KRAS–villous relationship. Bar magnitude indicates the estimated percentage change in the KRAS–villous score coefficient after adjustment for each epithelial program, while bar direction indicates whether the program is increased or decreased in KRAS-mutant lesions. Red asterisks denote KRAS–program associations, and blue asterisks denote program–villous associations after adjustment for KRAS. **(G)** Schematic summary of spatially organized epithelial and microenvironmental remodeling along the tubular–villous axis in colorectal adenomas. Tubular regions retain WNT/stem-associated epithelial features, including CDX2, SATB2, LGR5 and SMOC2, whereas villous regions show greater regenerative/fetal-like epithelial activity, characterized by ANXA1, MMP7, EMP1, MSLN and IL33. These changes are accompanied by differences in epithelial organization, nuclear morphology and texture, together with stromal and myeloid remodeling and altered signaling programs. The right panel summarizes selected transcriptional programs and candidate signaling pathways associated with villous architecture.

We compared this whole-lesion measure with scores from the separately trained patch-level model. Villous burden was defined as the mean positive component of patch-level scores across all patches within each lesion, whereas tubular burden represented the mean magnitude of the negative component across the same patches. These measures therefore reflected both the extent and strength of villous- and tubular-like regions. Patch-derived villous burden showed a strong positive association with the TITAN-derived whole-lesion score (Spearman ρ = 0.620), whereas tubular burden was negatively associated (ρ = −0.292) (Figure 5C). These findings indicate agreement between the two approaches, with a stronger association between the whole-lesion score and villous burden. Matched bulk transcriptomes showed corresponding differences across the architectural axis. Many of the same epithelial genes showed concordant associations with both whole-lesion villous score and patch-derived villous burden, with opposite associations with tubular burden (Figure 5D). MUC5AC, MSLN, REG4, CEACAM6, MMP7, KRT7, ANXA1, IL33, COL17A1 and other remodeling-associated genes increased with villous architecture, whereas CDX2, RGMB, SMOC2 and SATB2 were associated with the more tubular end of the axis. LGR5 showed a weaker relationship with whole-lesion villous score but was positively associated with tubular burden. Literature-derived transcriptional signatures showed a related pattern across villous score, patch-derived villous burden and tubular burden. The strongest positive correlations with whole-lesion villous score included iCMS3-related (Spearman ρ = 0.33), SSL metaplasia (ρ = 0.32) and fetal (ρ = 0.25) programs, which also tended to correlate positively with villous burden and negatively with tubular burden. The BM breaching-associated signature showed a similar pattern, whereas TGF-β and Hedgehog signaling signatures showed weaker positive associations with whole-lesion villous score (Figure 5D). Stem-associated programs showed weaker or negligible correlations with whole-lesion villous score (ρ = −0.13 for the mouse stem signature, −0.03 for the human stem signature and 0.01 for the CBC signature) and tended to increase with tubular burden, whereas WNT-related programs showed weak, near-neutral or positive associations with villous score and villous burden. The aPKC-deficiency-associated metaplastic signature showed little association with villous score or villous burden, but was negatively associated with tubular burden. Single-cell-derived Hotspot modules were similarly organized, with EMT/plasticity, metaplastic and MYC/E2F-associated modules increasing toward villous architecture, whereas the stem-associated M15 module was preferentially associated with more tubular tissue (Figure 5D). These associations linked several epithelial remodeling programs to whole-lesion architecture, consistent with the spatial analyses.

We extended this comparison to the wider adenoma spectrum by comparing 420 TAs with low-, intermediate- and high-villous tertiles of the 909 TVAs (Figure S7B). TA and lower-villous TVAs showed relatively higher expression of several colonic identity and stem-associated genes, including CDX2, SATB2, LGR5, SMOC2 and RGMB, whereas these features were generally lower in higher-villous TVA groups. This broader TA-to-TVA comparison therefore recapitulated part of the stem/crypt-associated attenuation identified by GOTFlow, although individual genes showed different relationships with continuous villous score within TVA. In contrast, MUC5AC, MSLN, REG4, CEACAM6, TACSTD2, MMP7, KRT7, ANXA1, IL33 and COL17A1 increased toward high-villous TVA. Transcriptional signatures and Hotspot modules showed broadly similar patterns. Stem-associated and differentiated intestinal programs were stronger in TA and lower-villous TVA, whereas regenerative, fetal, YAP-associated, oncofetal, metaplastic, iCMS3-related and BM breaching-associated signatures, together with EMT/plasticity and MYC/E2F modules, generally increased toward high-villous TVA (Figure S7B). In contrast, the aPKC-deficiency-associated metaplastic signature showed a non-monotonic pattern across TA and TVA groups, with relatively high activity in TA and high-villous TVA but the lowest activity in intermediate-villous TVA (Figure S7B).

Using the gene weights from Figure 1B, we derived a sample-level TA-to-TVA transcriptional score in the bulk cohort. This score was positively correlated with continuous whole-lesion villous score across the 909 TVAs and showed a progressive increase from TA through low-, intermediate- and high-villous TVA (Figure S7C). Thus, the TA-to-TVA transcriptional axis was also apparent within TVA as villous architecture increased.

Despite these reproducible associations, villous score did not distinguish a discrete global transcriptional subtype. Unsupervised PCA and UMAP of the matched bulk expression profiles showed substantial overlap among TVAs with different villous scores, and villous score correlated only weakly with the major principal components (Figure S7D). Villous architecture therefore represented a specific transcriptional axis within the broader molecular heterogeneity of TVA rather than a distinct bulk molecular class. To identify genes associated with this continuous architectural variation, we applied ElasticNet regression to whole-lesion villous scores. Positively associated genes included epithelial remodeling-related features, including MMP7, IL33 and DKK4, whereas negatively associated genes included markers of differentiated intestinal identity, including ZG16 and SLC26A3 (Figure 5E; Table S4). These genes were separated into villous-positive and villous-negative transcriptional programs and projected onto the single-cell polyp epithelial states. P_E3_regenerative and P_E6_regenerative showed the strongest shift toward the villous-positive program, whereas differentiated populations, particularly P_E4_enterocyte_like, showed stronger villous-negative activity (Figure 5E). The transcriptional features associated with whole-lesion morphology therefore mapped onto epithelial states independently identified by the single-cell and spatial analyses (Figure 2F; Figure 3D,E).

NMF of ElasticNet-selected candidate genes resolved three transcriptional programs with distinct distributions along the villous-score axis (Figure S7E,F; Table S4). TVAs dominated by P1 showed the highest villous scores and stronger regenerative, fetal, metaplastic and TGF-β-related programs, whereas P3-dominant TVAs were enriched toward the lower-villous end and retained greater intestinal differentiation and stem-associated activity. P2 showed a broader distribution, characterized by proliferative and WNT/stem programs together with relatively higher Hedgehog signaling activity (Figure S7G). Hotspot modules showed a similar organization.

We then examined how genotype related to epithelial and architectural variation. Somatic mutation data were available for 359 of the 909 TVAs, and genotype-related analyses were restricted to this subset. Recurrent somatic alterations were distributed across the full villous-score range within this subset, with APC alterations common throughout (Figure S8A). KRAS mutation was associated with both the epithelial and morphological phenotype. KRAS-mutant TVAs had higher whole-lesion villous scores and stronger villous-associated transcriptional signatures, together with greater representation of regenerative epithelial programs (Figure 5F). In contrast, differentiated enterocyte-like programs were lower in KRAS-mutant lesions. Associations between KRAS status and the examined binary clinicopathological variables were comparatively weak (Figure S8B).

Consistent with these differences, deconvolved epithelial states showed distinct relationships with continuous villous architecture. P_E3_regenerative was positively correlated with villous score, whereas P_E4_enterocyte_like showed negative associations (Figure S8C). We assessed whether epithelial-state composition partly explained the statistical association between KRAS and villous score. In mediation-style regression analyses, adjustment for individual epithelial programs partially attenuated the KRAS–villous association, with the largest attenuation observed for P_E3_regenerative and P_E4_enterocyte_like (Figure 5F). KRAS mutation was associated with increased P_E3_regenerative and reduced P_E4_enterocyte_like, and adjustment for these programs produced the greatest attenuation of the KRAS–villous association. Other epithelial populations showed smaller effects.

We next examined whether transcriptional pathway activities were associated with villous architecture independently of KRAS status and clinicopathological factors. Each pathway was evaluated in a separate multivariable model adjusted for KRAS mutation status, age, sex, polyp size (≥10 mm), the log-transformed number of polyps at the index colonoscopy, and lesion location. TGF-β, YAP-associated and apical-junction programs remained positively associated with villous architecture, whereas several RAF-, canonical WNT- and MAPK-related pathways showed weaker or non-significant associations (Figure S8D). These findings indicate that the transcriptional variation associated with villous architecture was not fully captured by KRAS status alone.

Together, these analyses show that increasing villous architecture is associated with a shift from differentiated intestinal and selected stem-associated features toward regenerative and remodeling-related programs, while WNT-associated transcriptional programs remain detectable. KRAS mutation was associated with this variation but did not fully explain it, with TGF-β, YAP-associated and junctional programs showing additional associations with villous architecture. These lesion-level findings extend the spatially organized tissue-state remodeling observed at the regional level (Figure 5G).

### Villous-associated remodeling is linked to dysplasia and metachronous outcomes

We finally examined the pathological and surveillance associations of villous-related molecular and architectural variation. High-grade dysplasia (HGD) in the index TVA showed different associations with transcriptional and architectural measures. Whole-lesion villous scores did not differ significantly between TVAs with and without HGD (Figure S8E). In contrast, the villous transcriptional signature derived from genes associated with continuous villous score was significantly higher in TVAs containing HGD than in those without HGD, although the effect size was modest (Cliff’s δ = 0.173; Figure 6A). The villous-positive component of this program mapped preferentially to the regenerative epithelial states identified in the single-cell analysis (Figure 5E). In multivariable logistic regression, a one-standard-deviation increase in the villous transcriptional signature was associated with higher odds of HGD after adjustment for age, sex, polyp size, lesion location and the number of polyps at the index colonoscopy (OR = 1.23, 95% CI 1.02–1.48, P = 0.030; Figure 6B). Polyp size was also independently associated with high-grade dysplasia in the same multivariable model. In the original 20% test subset, the association showed the same direction but was not statistically significant (unadjusted OR = 1.34, 95% CI 0.93–1.94, P = 0.121; n = 182). Thus, HGD was associated with villous-linked transcriptional remodeling rather than the whole-lesion architectural score.

**Figure 6.**
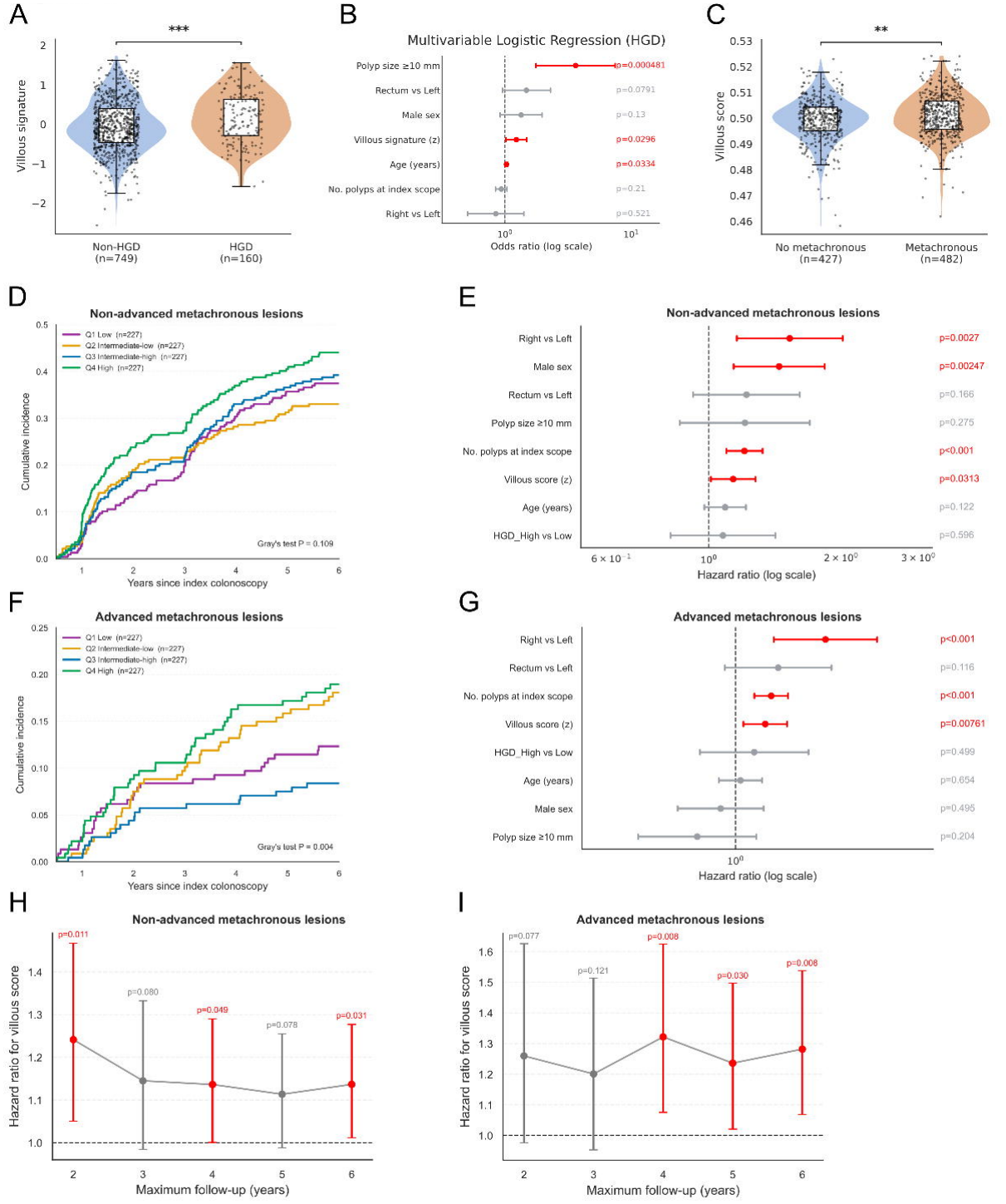
Villous-associated remodeling is linked to dysplasia and metachronous outcomes. **(A)** Villous transcriptional signature scores in TVAs with and without high-grade dysplasia (HGD; non-HGD, n = 749; HGD, n = 160). Signature scores were standardized across the TVA cohort. Violin plots show score distributions and box plots show the median and interquartile range, with individual lesions overlaid. Groups were compared using a two-sided Mann–Whitney U test. The effect size was small (Cliff’s δ = 0.173, 95% CI 0.075–0.271; AUC = 0.587, 95% CI 0.538–0.635). **(B)** Multivariable logistic regression analysis of HGD. Points indicate adjusted odds ratios and horizontal lines indicate 95% confidence intervals. The villous transcriptional signature was modeled per one-standard-deviation increase. The model was adjusted for age, sex, polyp size, lesion location and number of polyps at the index colonoscopy. **(C)** Whole-lesion villous scores in patients with (n = 482) and without (n = 427) subsequently detected metachronous lesions. Violin plots show score distributions and box plots show the median and interquartile range, with individual lesions overlaid. Groups were compared using a two-sided Mann–Whitney U test. The effect size was small (Cliff’s δ = 0.106, 95% CI 0.033–0.179; AUC = 0.553, 95% CI 0.516–0.589). **(D)** Cumulative incidence of non-advanced metachronous lesions according to villous-score quartile from 6 months to 6 years after index colonoscopy (n = 908; 227 per quartile), with advanced metachronous lesions treated as competing events. Differences were assessed using Gray’s test. A 6-month landmark was applied. **(E)** Multivariable cause-specific Cox proportional hazards analysis of non-advanced metachronous lesions. Points indicate hazard ratios and horizontal lines indicate 95% confidence intervals. Villous score was modeled per one-standard-deviation increase. The model was adjusted for age, sex, index polyp size, number of polyps at the index colonoscopy, lesion location and baseline dysplasia status. **(F)** Cumulative incidence of advanced metachronous lesions according to villous-score quartile from 6 months to 6 years after index colonoscopy (n = 908; 227 per quartile), with non-advanced metachronous lesions treated as competing events. Differences were assessed using Gray’s test. A 6-month landmark was applied. **(G)** Multivariable cause-specific Cox proportional hazards analysis of advanced metachronous lesions. Points indicate hazard ratios and horizontal lines indicate 95% confidence intervals. Villous score was modeled per one-standard-deviation increase, with adjustment for the same clinicopathological covariates as in (**E**). **(H, I)** Sensitivity analyses across different maximum follow-up windows for non-advanced metachronous lesions **(H)** and advanced metachronous lesions **(I)**. All analyses used a 6-month landmark. Points indicate adjusted hazard ratios per one-standard-deviation increase in villous score, and error bars indicate 95% confidence intervals. Separate Cox models were fitted at each maximum follow-up window using the same covariates as in **(E)** and **(G)**. These exploratory analyses used unadjusted P values across overlapping follow-up windows.

We then examined lesions detected during surveillance. Baseline TVAs from patients who subsequently developed a metachronous lesion had modestly but significantly higher villous scores than those from patients without a metachronous lesion during follow-up (n = 482 versus n = 427; Cliff’s δ = 0.106; Figure 6C). Because lesions detected very soon after the index procedure may include lesions that were already present but not detected initially, subsequent time-to-event analyses were performed using a 6-month landmark. Patients without sufficient follow-up beyond this landmark were excluded from the corresponding analyses.

For non-advanced metachronous lesions, cumulative incidence did not differ significantly across villous-score quartiles (Gray’s test P = 0.109; Figure 6D), with no clear monotonic pattern across quartiles. In an adjusted cause-specific Cox model including age, sex, index polyp size, number of polyps at the index colonoscopy, lesion location and baseline dysplasia, villous score remained associated with non-advanced metachronous lesions (HR per standard-deviation increase = 1.14, 95% CI 1.01–1.28, P = 0.031; Figure 6E). The effect estimate was larger for advanced metachronous lesions. Cumulative incidence differed significantly across villous-score quartiles (Gray’s test P = 0.004; Figure 6F), with Q4 and Q2 showing higher cumulative incidence than Q1 and Q3 rather than a strictly monotonic increase. In the corresponding multivariable cause-specific Cox model, villous score remained associated with advanced metachronous lesions after adjustment for the same clinicopathological variables (HR per standard-deviation increase = 1.28, 95% CI 1.07–1.54, P = 0.008; Figure 6G). This association was similar in a sensitivity analysis allowing the effect of right-sided lesion location to vary over time (HR = 1.27, 95% CI 1.05–1.52, P = 0.012). Adding villous score to models containing established clinicopathological variables improved model fit for both non-advanced (likelihood ratio P = 0.030) and advanced metachronous lesions (P = 0.008), although the increases in C-index were small (ΔC = 0.003 and 0.014, respectively). Thus, higher continuous villous scores were associated with advanced metachronous lesions after adjustment for clinicopathological factors.

As a sensitivity analysis, we examined these associations across different follow-up windows. For non-advanced metachronous lesions, the estimated association was strongest when follow-up was restricted to 2 years (HR = 1.24, P = 0.011; Figure 6H), although effect estimates and statistical significance varied across windows. For advanced metachronous lesions, positive associations were observed across the examined windows, with stronger statistical evidence at longer follow-up durations (Figure 6I). Given the overlapping follow-up windows and multiple comparisons, these patterns should be interpreted cautiously rather than as evidence of distinct temporal effects. These clinical associations are exploratory and require independent validation.

## Discussion

Villous architecture has long marked more advanced histology within the conventional WNT-driven adenoma pathway, yet its underlying biology has remained poorly defined. TVA retained conventional WNT/stem programs alongside regenerative epithelial states with fetal-like, metaplastic, inflammatory and tumor-associated features. These states showed distinct spatial distributions: WNT/stem-like states predominated in more tubular regions, whereas regenerative states were enriched in villous regions alongside stromal and myeloid remodeling. Across 909 TVAs, quantitative villous architecture tracked this shift toward regenerative programs and away from differentiated intestinal features. The villous-associated transcriptional program was associated with HGD, whereas quantitative villous architecture was associated with metachronous outcomes. Thus, villous architecture provides a tissue-level readout of spatially organized epithelial and microenvironmental remodeling in premalignant colorectal adenomas.

A defining feature of TVA was the coexistence of intestinal identity and acquired metaplastic programs. MUC5AC expression was already elevated in tubular regions of TVA compared with TA and increased further in villous regions, while CDX2 remained detectable, in contrast to SSL, where MUC5AC expression accompanies more extensive CDX2 attenuation^7^. Single-cell data reinforced this distinction. Regenerative populations expressed ANXA1, MMP7, MSLN, IL33, MUC5AC, KRT7 and other remodeling-associated genes, but most retained CDX2. MUC5AC was also present along a separate differentiated goblet-like trajectory, indicating that this marker alone does not define the regenerative state. These findings support constrained epithelial plasticity rather than complete lineage replacement. Importantly, the shift toward regenerative epithelial states did not coincide with a uniform loss of WNT-associated activity. Although canonical stem-associated genes such as LGR5, SMOC2 and RGMB were relatively attenuated along the TA-to-TVA transition and in regenerative epithelial populations, WNT-related transcriptional activity remained detectable. Spatial profiling further showed that AXIN2 expression extended beyond the crypt base in adenomatous epithelium, while lesion-level analyses revealed weak, near-neutral or positive associations between several WNT-related programs and villous architecture, rather than a consistent negative association. Notably, DKK4 was positively associated with whole-lesion villous score. As a β-catenin/TCF-responsive WNT inhibitor, DKK4 may reflect negative feedback within a WNT-active state^55,56^. Villous remodeling may therefore involve altered WNT-related signaling without abandoning the canonical WNT-driven adenoma program.

This epithelial-state diversity also places TVA within the broader adenoma–carcinoma continuum. WNT/stem-associated states were already prominent in TA, while regenerative states became more abundant in TVA and shared transcriptional features with tumor-associated epithelial states. Within the predefined GOTFlow graph, TA preferentially connected to TVA rather than directly to tumor states, whereas TVA showed no marked preference between the iCMS2 and iCMS3 tumor-directed routes. This pattern does not establish linear progression or replacement of WNT/stem states. Instead, both programs coexisted, with their balance varying between lesions and across regions. The similarity of TVA regenerative states to serrated-associated epithelial programs suggests that regenerative and metaplastic features may be shared across different colorectal precursor pathways. Their overlap with iCMS3-associated tumor programs further suggests that these features may not be restricted to the serrated pathway. This coexistence is consistent with a dynamic crypt-base columnar (CBC)–regenerative stem cell (RSC) phenotypic spectrum in colorectal neoplasia, in which stem-cell state is influenced by both epithelial genotype and extrinsic signaling rather than representing mutually exclusive fixed identities^43^. Related epithelial plasticity has been implicated in colorectal cancer progression^57^ and was already evident in premalignant TVA, where epithelial states showed recurrent spatial organization across independent lesions. Whether this spatial organization becomes disrupted during malignant progression, alongside the loss of organized tubular–villous architecture, remains an important question.

Spatial profiling linked regenerative epithelial states to distinct local stromal and immune environments. High-villous regions with regenerative epithelium were enriched in F3+ and MMP1+ fibroblasts, extracellular matrix programs and inflammatory signaling. The enrichment of the BM breaching-associated signature further highlighted remodeling-related transcriptional programs at the epithelial–stromal interface. TVA-associated F3+ fibroblasts also showed increased expression of CTHRC1, INHBA, WNT5A, LOXL2 and other remodeling-related genes compared with their counterparts in TA. These findings extend prior evidence of pre-cancer-associated fibroblast expansion in advanced colorectal polyps^2^. Alongside these stromal changes, villous regions showed lower T-cell-associated signals and greater representation of SPP1+/MMP+ macrophages, consistent with a stromal–myeloid-enriched environment. The reduction in T-cell-associated signals is consistent with architecture-stratified studies of human colorectal precursor lesions, in which increasing villous content was associated with attenuation of several immune features, including reduced intraepithelial CD8+ T-cell density in conventional adenomas^58,59^. MMP7 and IL33, which were enriched in regenerative epithelial states and associated with villous architecture across spatial and bulk analyses, offer potential epithelial links to this microenvironment. MMP7 is a canonical WNT/β-catenin target expressed in precancerous intestinal adenomas and has been implicated in epithelial remodeling and tumorigenesis in both inflammatory and oncogenic contexts^60–64^. Similarly, epithelial-derived IL-33 can activate stromal populations and promote intestinal polyposis^65^.

CellChat and COMMOT identified several candidate communication programs, including non-canonical WNT, TGF-β, HGF-MET, EGF-family and SPP1 signaling. Although computationally inferred here, several pathways have functional precedent in CRC. WNT5A-FZD7 signaling can activate a non-canonical WNT program linked to colorectal cancer cell migration and metastasis, CAF-derived HGF can promote CD44-associated adhesive and migratory behavior through MET signaling, and SPP1–CD44 communication is supported by spatial and functional studies of the human CRC microenvironment^66–68^. These candidate interactions are consistent with mechanisms of epithelial–stromal crosstalk described in intestinal repair and development. During intestinal repair, extracellular matrix remodeling activates FAK/Src-YAP/TAZ signaling and drives fetal-like epithelial reprogramming^38^. Mesenchymal Wnt5a has also been shown to support colonic crypt regeneration by potentiating epithelial TGF-β signaling through Ror2^69^. Beyond epithelial-state regulation, studies of intestinal villus morphogenesis have shown that PDGFRA-high subepithelial mesenchymal aggregates generate contractile forces that bend the overlying epithelium, supported by MMP-dependent matrix remodeling^70^. Although untested in adenomas, these mechanisms raise the possibility that stromal remodeling helps shape epithelial state and tissue geometry.

Villous remodeling was associated with KRAS genotype but was not explained by KRAS alone. KRAS-mutant TVAs had higher villous scores, stronger villous-associated transcriptional programs and greater representation of regenerative epithelial states, whereas APC alterations were broadly distributed across the architectural spectrum. The association between KRAS and villous architecture was partly attenuated after accounting for epithelial-state composition, particularly regenerative and enterocyte-like programs. However, TGF-β, YAP-associated and apical-junction programs remained associated with villous score after adjustment for KRAS status and clinicopathological variables. The enrichment of apical- and tight-junction programs in P_E3_regenerative relative to P_E1_stem_like further suggests that regenerative epithelial plasticity can coexist with junction-associated transcriptional features in TVA. Together, these findings suggest that KRAS-associated epithelial-state changes coexist with additional signaling-related variation along the villous axis, consistent with previous reports linking KRAS mutation to villous architecture in human adenomas^71,72^. Among these signaling programs, TGF-β was recurrently associated with epithelial states, spatial gradients, stromal remodeling, inferred cell–cell communication and whole-lesion villous architecture. Hedgehog signaling was also associated with villous architecture, although its distribution across bulk transcriptional programs was less uniform. In intestinal regeneration, TGFB1 has been shown to induce fetal-like epithelial reprogramming through a YAP/TEAD–SOX9 circuit, with contributions from monocyte/macrophage and mesenchymal compartments^73^. Epithelial aPKC deficiency has also been linked to stem-cell loss, metaplastic reprogramming and hyaluronan-dependent microenvironmental remodeling^42,49^. In our study, the aPKC-deficiency-associated metaplastic signature was enriched in P_E3_regenerative and in selected villous regions, but showed non-monotonic changes across the inferred lesion transitions and little association with whole-lesion villous score in bulk transcriptomic data. Together with the regional reduction in epithelial aPKC-associated staining, these observations suggest a possible association between aPKC-related metaplastic programs and local epithelial remodeling in villous regions.

Nuclear morphology provided an additional histological correlate of this tissue-state remodeling. In TVA, villous regions showed greater inter-nuclear spacing, smaller nuclei, increased convexity and solidity, greater elongation, and altered hematoxylin texture. These associations remained evident in patient-adjusted analyses, while nuclear texture associations persisted after adjustment for nuclear area. INSIGHT^74^ similarly identified increased nuclear solidity and circularity as risk-associated morphometric features in stage II–III CRC, with higher-risk regions also characterized by epithelial dedifferentiation, fetal-like programs and increased stromal content. The overlap with TVA features suggests that selected morphological changes associated with epithelial remodeling are already present before invasion, without implying equivalent prognostic significance in adenomas and invasive cancer. Although these H&E features do not directly measure chromatin state or tissue mechanics, they may provide an additional morphological readout of epithelial remodeling along the tubular–villous axis, given emerging evidence that nuclear deformation can influence chromatin state and cell-fate transitions^53^, while mechanical gradients can contribute to the spatial organization of epithelial plasticity in colorectal tumors^54^.

Complementary image-based models captured villous architecture at regional and whole-lesion scales. The supervised patch model quantified tubular–villous heterogeneity within lesions, whereas TITAN summarized the overall architectural balance of each whole slide. Their correlation supported concordant assessment of architectural variation across spatial scales. At the transcriptional level, however, this architectural variation did not correspond to discrete groups in unsupervised bulk analyses. Instead, its molecular associations were evident through epithelial programs identified by single-cell, GOTFlow and spatial analyses. Increasing villous score was positively associated with the TA-to-TVA transcriptional score, indicating substantial overlap between lesion-type-associated and morphology-associated remodeling. The two axes were nevertheless not identical: the TA-to-TVA transition showed more prominent attenuation of stem/crypt-associated features, whereas within TVA the strongest negative lesion-level associations involved differentiated intestinal programs. Both axes converged on increasing regenerative, fetal, YAP-associated and metaplastic activity. NMF of villous-associated genes similarly distinguished a regenerative high-villous P1 program from a more differentiated P3 program. Together with the lack of clear separation in global bulk transcriptional profiles, these findings suggest that villous score captures a continuous axis of epithelial-state variation rather than a discrete molecular subtype. This continuous formulation may help address a practical limitation of conventional histology, as previous studies have reported interobserver variability in assessing villous architecture^75,76^. The observed correlation with pathologist-estimated villous proportions supports the histological relevance of the TITAN-derived score. Automated continuous scoring may therefore complement conventional assessment by providing a standardized measure of architectural variation across large cohorts.

HGD was associated with villous-linked transcriptional remodeling but not with whole-lesion villous score, despite the reported association between categorical villous histology and HGD in conventional adenoma cohorts^18^. Because HGD can be focal and section-dependent, a whole-slide architectural score may not capture the same changes as a molecular signature. Villous morphology and dysplasia may therefore represent partially overlapping manifestations of epithelial-state remodeling rather than a simple morphological progression from one to the other. Metachronous outcomes, however, require a different interpretation from HGD in the index lesion. Higher villous scores were associated with subsequent metachronous lesions after adjustment for established clinicopathological factors, with a numerically larger effect estimate for advanced lesions. The non-monotonic quartile pattern suggests that this association may not follow a simple dose–response relationship. Sensitivity analyses across follow-up windows showed some variation in effect estimates, but did not establish a clear temporal pattern. Because the index TVA had been removed, these associations may reflect factors beyond the biological behavior of the original lesion. Early events could include missed lesions, whereas later events might reflect persistent patient-level susceptibility or a field effect. Supporting the biological plausibility of such persistent tissue-level effects, recent experimental work demonstrated that colonic stem cells can retain inflammation-induced epigenetic memory that promotes subsequent APC-driven tumor growth^77^.

In summary, our findings establish tubular–villous heterogeneity as a spatial framework for understanding epithelial-state variation within TVA. Villous architecture tracked regenerative epithelial programs, stromal–myeloid remodeling and coordinated cellular and nuclear reorganization. Clinically, higher villous scores were associated with metachronous lesions, whereas HGD was associated with the villous-linked transcriptional program. The quantitative villous score thus provides a tissue-level readout of biologically relevant remodeling beyond categorical histology.

**Supplementary Figure 1.**
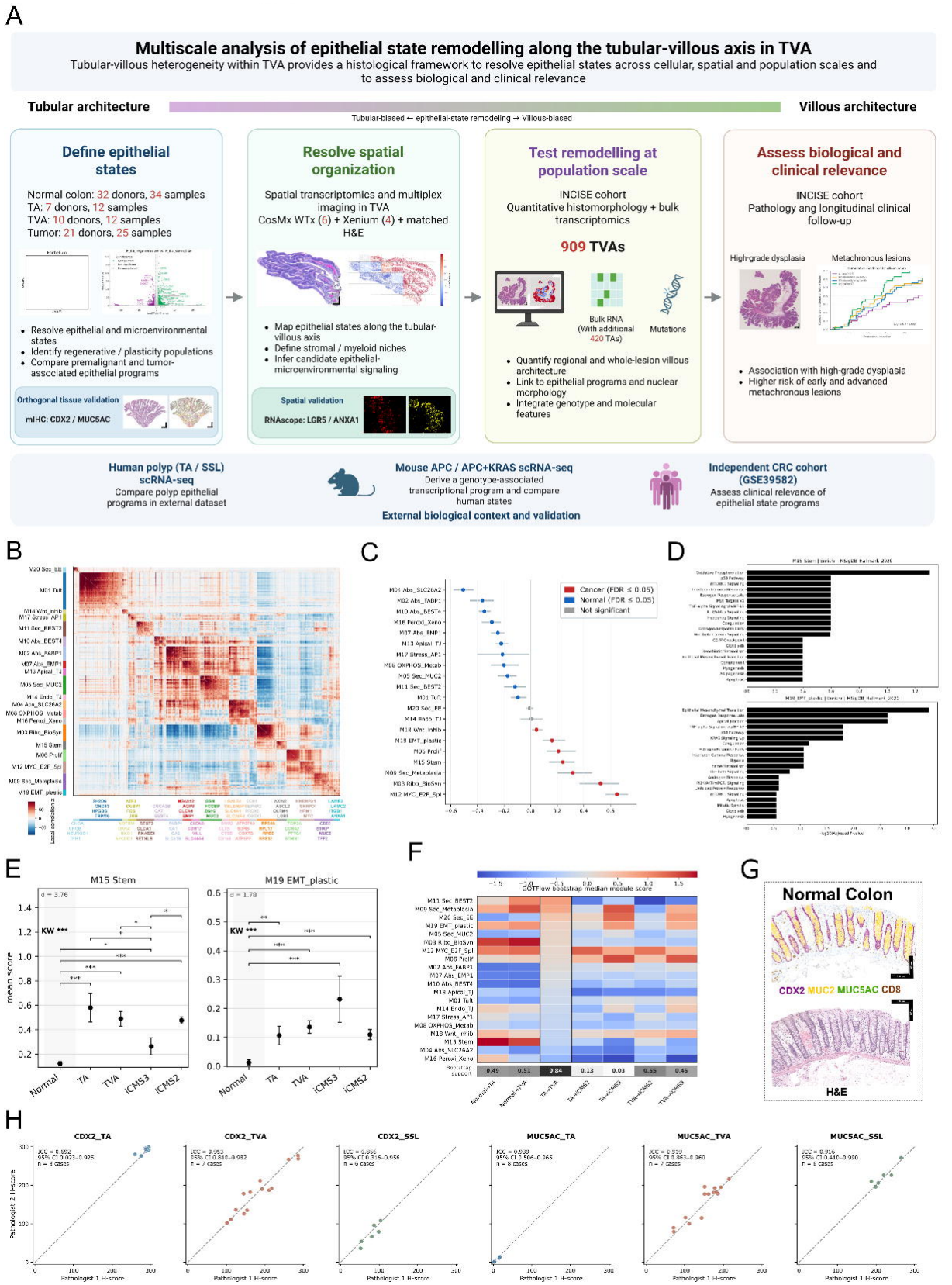
Study overview, epithelial transcriptional analyses and histopathological validation. **(A)** Overview of the study framework. Single-cell RNA sequencing across normal colon, TA, TVA and colorectal cancer was first used to define epithelial and microenvironmental cell states and to identify regenerative/plasticity-associated epithelial populations. The integrated single-cell atlas comprised normal colon (32 donors, 34 samples), TA (7 donors, 12 samples), TVA (10 donors, 12 samples) and colorectal cancer (21 donors, 25 samples). For analyses comparing lesion types, donors were treated as independent biological replicates. Spatial transcriptomics and complementary tissue imaging were then used to determine how these states are organized along the tubular–villous axis and to characterize associated stromal–myeloid niches and candidate intercellular signaling programs. The spatial analyses included six previously published whole-transcriptome CosMx TVA samples from Crowell et al.^34^ and four newly generated Xenium sections (one normal colon, one TA and two morphologically distinct TVAs), with matched H&E images. The identified biology was subsequently examined at population scale in the INCISE cohort of 909 TVAs using quantitative H&E histomorphology, bulk transcriptomics, somatic mutation data available for 359 lesions, and clinical follow-up. Multiplex immunohistochemistry and RNAscope provided orthogonal tissue-level validation, while external human polyp, published mouse APC/APC+KRAS and independent colorectal cancer datasets provided additional biological context and comparison. **(B)** Local correlation heatmap of Hotspot-derived epithelial gene modules. Module identities and representative genes are indicated. **(C)** Differences in Hotspot module activity between cancer and normal epithelial donors. Points indicate mean differences (tumor minus normal), and horizontal lines indicate 95% confidence intervals. Positive values indicate higher activity in tumor donors and negative values higher activity in normal donors. Red and blue indicate significantly higher activity in tumor and normal donors, respectively (FDR ≤ 0.05); gray indicates non-significant modules. **(D)** Functional annotation of representative Hotspot modules using Hallmark gene sets. Bars show −log_₁₀_-transformed adjusted enrichment P values for selected pathways associated with the M15 stem and M19 EMT/plasticity modules. **(E)** Activity of the M15 stem and M19 EMT/plasticity modules across normal, TA, TVA, iCMS3 and iCMS2 epithelial donors. Points indicate mean module scores, and error bars indicate the standard error of the mean. Overall differences were assessed using the Kruskal–Wallis test; bracketed pairwise comparisons were assessed using two-sided Mann–Whitney U tests. Cohen’s d compares normal with pooled tumor donors. **(F)** Visualization of module-level GOTFlow feature scores using the same predefined transition graph. The heatmap shows the bootstrap median Hotspot module scores across the permitted transitions. Color indicates the direction and relative magnitude of the module score. The row below the heatmap shows the mean bootstrap support for each transition, calculated as the mean proportion of resampled source donors preferring that destination across valid bootstrap replicates. **(G)** Representative multiplex immunohistochemistry and H&E images of normal colon mucosa. CDX2, MUC2, MUC5AC and CD8 are shown in magenta, yellow, green and brown, respectively. Scale bars, as indicated. **(H)** Interobserver agreement in CDX2 (first three panels) and MUC5AC (last three panels) H-scores, stratified by histological group (TA, TVA and SSL). TVA includes paired tubular and villous regions from seven lesions. Agreement was assessed using a two-way random-effects, absolute-agreement intraclass correlation coefficient [ICC(2,1)]. Dashed lines indicate equality between assessments. Ninety-five percent confidence intervals were estimated using 4,000 case-level bootstrap resamples, preserving paired regions from the same TVA.

**Supplementary Figure 2.**
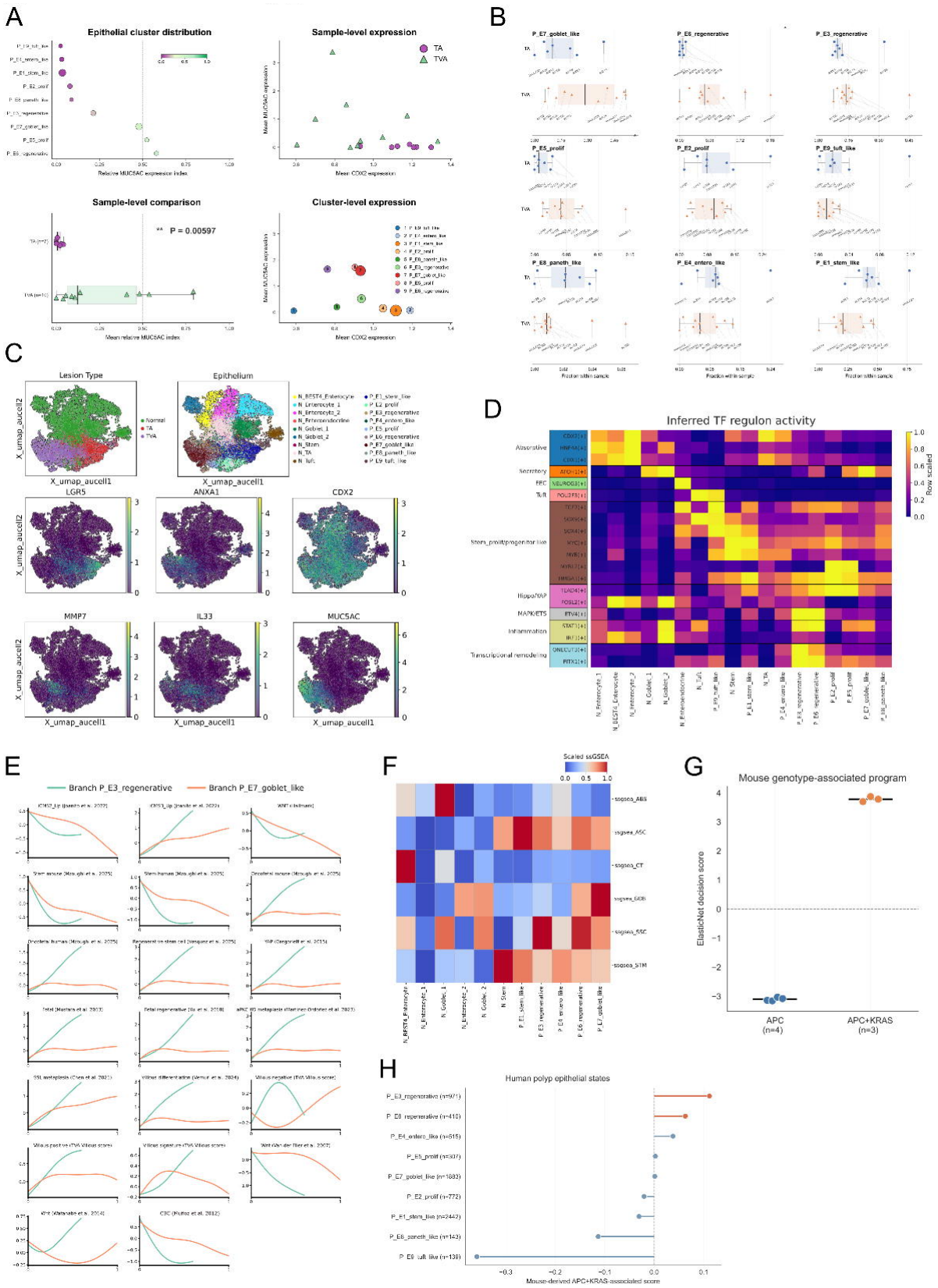
Characterization of polyp epithelial states and inferred state transitions. **(A)** CDX2–MUC5AC epithelial state index and expression distributions in TA and TVA. **Top left**, mean relative MUC5AC expression index across polyp epithelial states using pooled TA and TVA cells. Point size indicates cell number, and color represents the index value. **Bottom left**, comparison of donor-level mean index values between TA and TVA. Each point represents one donor; boxes indicate the interquartile range, central lines the median, and whiskers extend to 1.5 times the interquartile range. Groups were compared using a two-sided Mann–Whitney U test. Dashed lines indicate an index value of 0.5. **Top right**, donor-level mean CDX2 and MUC5AC expression in TA and TVA, with each point representing one donor. **Bottom right**, mean CDX2 and MUC5AC expression across epithelial states, with point size proportional to cell number. **(B)** Donor-level abundance of epithelial states in TA and TVA (7 TA donors and 10 TVA donors). Each point represents one donor. Groups were compared using two-sided Mann–Whitney U tests. **(C)** Regulon-based UMAP of epithelial cells from normal colon, TA and TVA, shown with representative annotations and markers. **(D)** Regulon activity across epithelial states. Mean AUCell scores are shown after row-wise scaling. **(E)** Dynamics of selected epithelial transcriptional signatures along the regenerative and goblet-like Palantir branches. Green and orange curves show branch-specific trends from P_E1_stem_like toward P_E3_regenerative and P_E7_goblet_like, respectively. **(F)** Mapping of polyp epithelial states to external colorectal polyp reference programs. Mean ssGSEA scores are shown after scaling across epithelial states. **(G)** Mouse-derived APC+KRAS-associated transcriptional program based on seven published mouse epithelial samples (four APC and three APC+KRAS). The program was derived using ElasticNet logistic regression on mouse-level pseudobulk expression profiles. Points represent individual mice, and horizontal lines indicate group means. Scores are in-sample ElasticNet decision scores. **(H)** Projection of the mouse-derived APC+KRAS-associated transcriptional program onto human polyp epithelial states. Points indicate mean coefficient-weighted scores for each epithelial state, calculated using mapped one-to-one orthologous genes after gene-wise expression standardization. Higher scores indicate greater relative alignment with the APC+KRAS-associated transcriptional program. Cell numbers are indicated for each state.

**Supplementary Figure 3.**
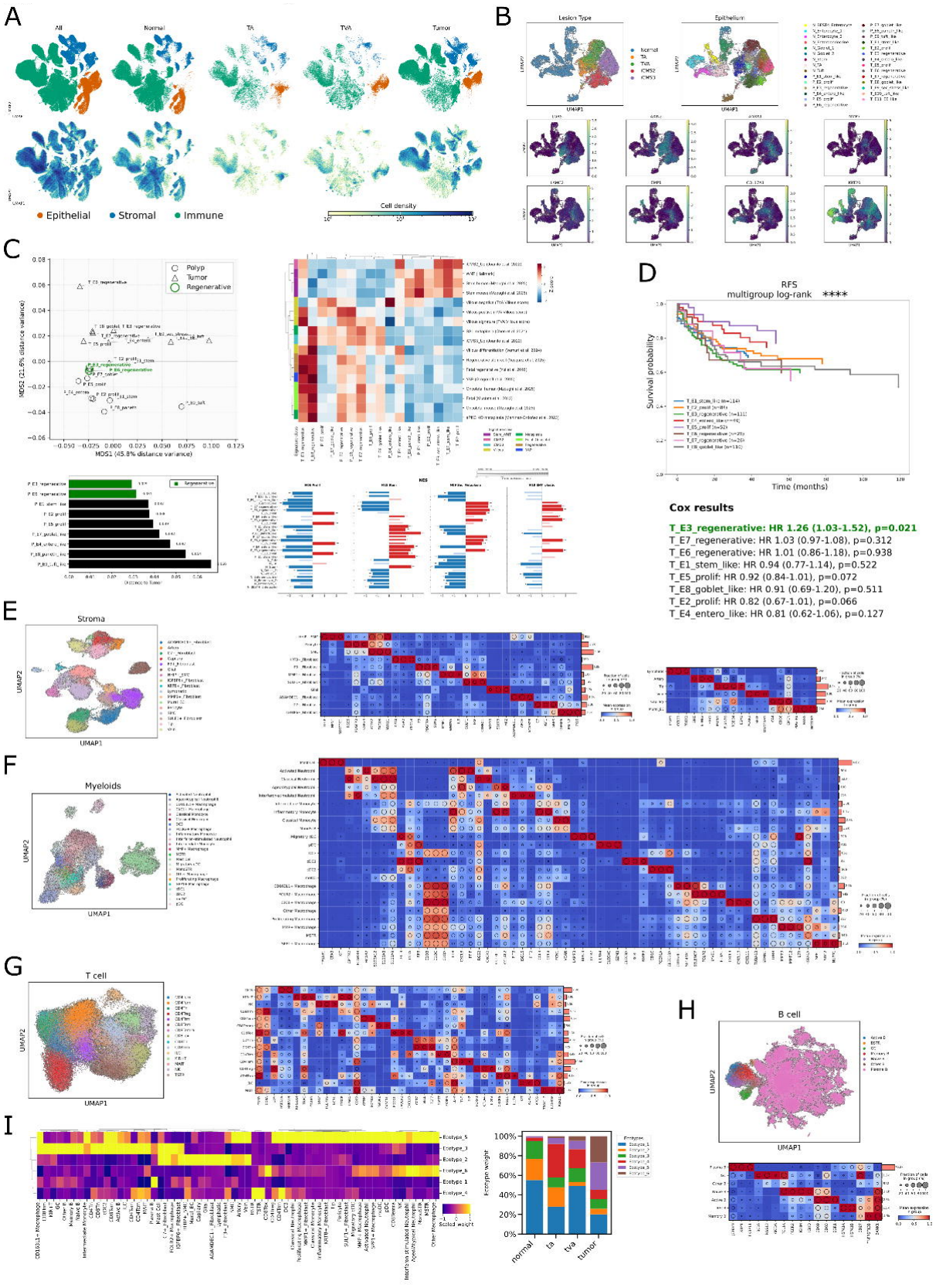
Epithelial and microenvironmental states across the normal–polyp–tumor continuum. **(A)** Integrated UMAP representation of epithelial, stromal and immune cells across Normal, TA, TVA and Tumor samples using a shared embedding. Corresponding density maps show the stage-specific distribution of cells. **(B)** Integrated UMAP of epithelial cells from normal colon, TA, TVA and tumor samples, colored by lesion type and annotated epithelial state. Lower panels show the expression of representative epithelial markers, including LGR5, AXIN2, ANXA1, MMP7, LAMC2, EMP1, COL17A1 and KRT20. **(C)** Transcriptional relationships between polyp and tumor epithelial states. **Left top**, classical MDS of epithelial-state pseudobulk profiles based on Pearson correlation distance. **Left bottom**, correlation distance of each polyp epithelial state to the tumor epithelial expression centroid; smaller values indicate greater transcriptional similarity to tumor states. Regenerative polyp states are highlighted. **Right top**, transcriptional module and external signature activity across polyp and tumor epithelial populations. **Right bottom**, enrichment of selected Hotspot-derived epithelial modules across the same states. **(D)** Relapse-free survival according to dominant deconvolved tumor epithelial state in the independent GSE39582 colorectal cancer cohort. The dominant state was defined as the state with the highest Bisque-estimated proportion in each tumor. Kaplan–Meier curves are shown for each dominant state; differences were assessed using a multigroup log-rank test. Text below the curves reports univariable Cox regression associations between continuous epithelial-state abundance and relapse-free survival. Hazard ratios and 95% confidence intervals are reported per interquartile-range increase in estimated abundance. **(E–H)** UMAP visualization and marker expression for annotated stromal **(E)**, myeloid/mast **(F)**, T-cell **(G)** and B-cell **(H)** populations across normal colon, TA, TVA and colorectal cancer samples. In the accompanying dot plots, dot size indicates the fraction of cells expressing each marker and color indicates mean scaled expression. **(I)** Six microenvironmental ecotypes inferred by NMF of donor-level non-epithelial cell-type composition. **Left**, cell-type loadings defining each ecotype. **Right**, relative ecotype-weight composition across normal, TA, TVA and tumor donors.

**Supplementary Figure 4.**
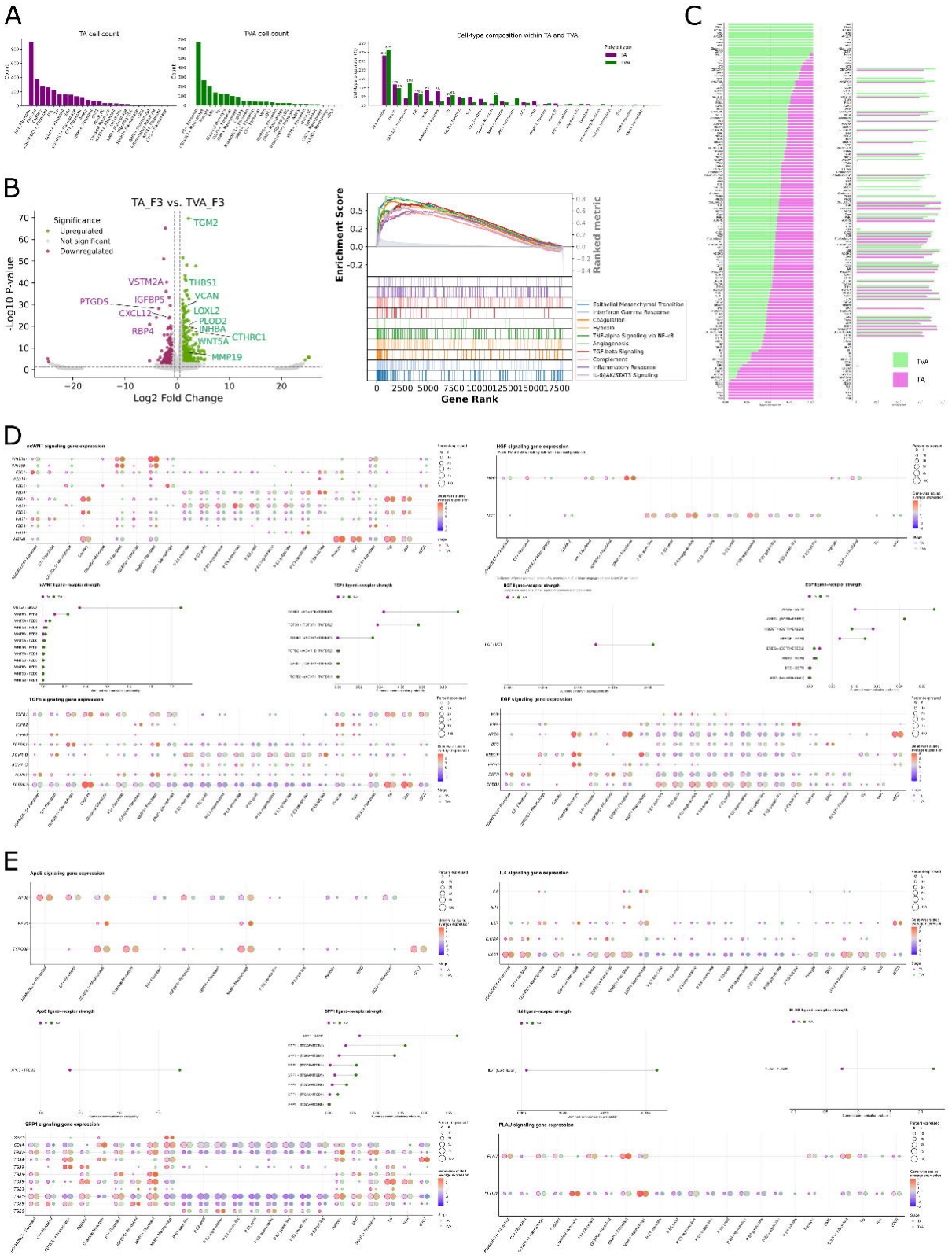
Fibroblast remodeling and altered cell–cell communication between TA and TVA. **(A)** Abundance and lesion-type composition of annotated non-epithelial populations in TA and TVA. **Left** and **Middle**, cell counts in TA and TVA, respectively. **Right**, cell-type composition within TA and TVA, showing the relative proportion of each cell type within each polyp type. **(B)** Transcriptional differences between TA- and TVA-associated F3+ fibroblasts. **Left**, differential gene expression in TVA-associated relative to TA-associated F3+ fibroblasts; positive log_₂_ fold changes indicate higher expression in TVA-associated fibroblasts. **Right**, gene set enrichment analysis based on the same comparison; positive enrichment indicates pathways enriched in TVA-associated F3+ fibroblasts. **(C)** Comparison of pathway-level CellChat communication activity between TA and TVA. Bars show the aggregated pathway-level information flow in each lesion type, with selected pathways displayed separately at right. **(D)** Expression and inferred interaction strength of selected morphogen and growth-factor signaling programs, including non-canonical WNT, HGF–MET, TGF-β-related and EGF-family signaling. In the expression dot plots, dot size indicates the percentage of cells expressing the gene and color indicates mean scaled expression. Dumbbell plots compare the total CellChat-inferred communication probability in TA and TVA for each ligand–receptor pair. **(E)** Expression and inferred interaction strength of selected inflammatory and remodeling-associated programs, including APOE–TREM2, SPP1–CD44/integrins, IL6–IL6R/IL6ST and PLAU–PLAUR signaling. Dot-plot and dumbbell-plot encodings are as described in **(D)**.

**Supplementary Figure 5.**
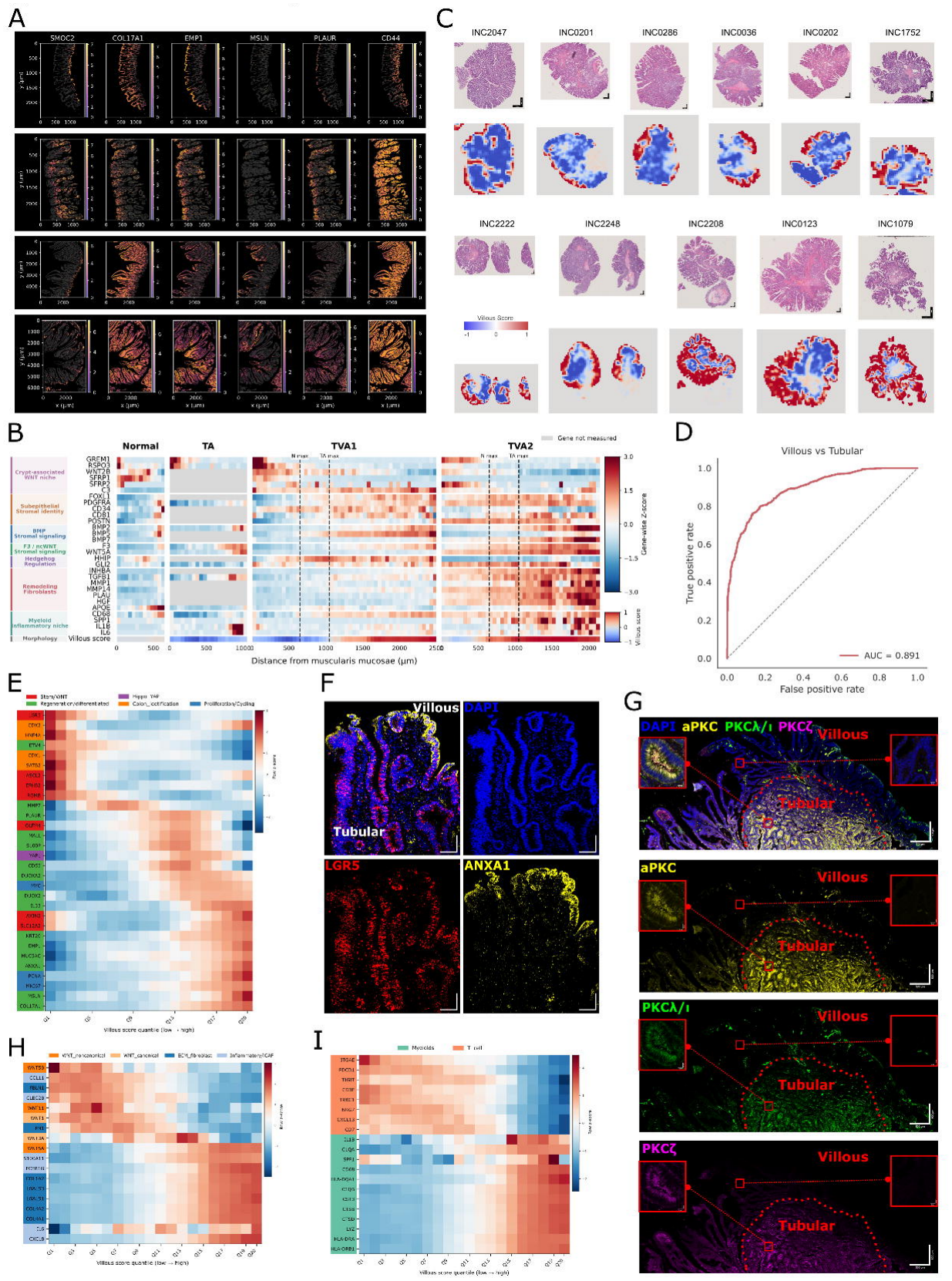
Regional epithelial and microenvironmental changes along the tubular–villous axis. **(A)** Spatial expression of selected epithelial genes associated with stem/WNT signaling and regenerative plasticity in representative Xenium ROIs from normal colon, TA and two TVAs (TVA1 and TVA2), corresponding to the regions shown in Figure 3A. Rows represent the four tissue types, from top to bottom. Spatial distributions of SMOC2, COL17A1, EMP1, MSLN, PLAUR and CD44 are shown using normalized gene expression. Color intensity indicates expression level. Scale and spatial coordinates are indicated in μm. **(B)** Spatial gradients of stromal signaling and myeloid inflammatory programs within the representative Xenium ROIs shown in Figure 3A. Selected genes represent crypt-associated WNT signaling, subepithelial stromal identity, BMP and non-canonical WNT signaling, Hedgehog regulation, fibroblast remodeling and myeloid inflammatory programs. Gene expression was averaged within consecutive 50-μm distance bins from the muscularis mucosae using stromal or myeloid cells, as appropriate, and displayed as gene-wise Z-scores across samples. The bottom row shows the mean H&E-derived regional villous score within each distance bin. Gray indicates genes not included in the corresponding Xenium panel as indicated. Dashed vertical lines mark the maximum analyzed distances in normal colon and TA. **(C)** Representative TVA H&E sections and corresponding patch-level villous-score maps from 11 lesions from INCISE. Blue indicates more tubular-like and red more villous-like architecture. Scale bars, as indicated. **(D)** External evaluation of the INCISE-trained regional villous scoring model using H&E sections matched to six independent CosMx TVA samples. Patches were labeled as villous or tubular when at least 50% of their annotated area belonged to the corresponding pathologist-defined region, with ambiguous patches excluded. The receiver operating characteristic (ROC) curve was calculated by pooling eligible patches across all six samples (AUC = 0.891). The dashed diagonal line indicates random classification (AUC = 0.5). **(E)** Patch-level expression of selected epithelial genes across increasing villous-score quantile bins. Patches containing at least five cells were retained; values represent mean expression within each bin after row-wise z-score scaling. **(F)** RNAscope validation of LGR5 and ANXA1 expression across tubular and villous regions of TVA. DAPI is shown in blue, LGR5 in red and ANXA1 in yellow (pseudocoloring). Scale bar, 100 μm. **(G)** Representative multiplex immunofluorescence images showing the regional distribution of aPKC-family protein staining across tubular and villous regions of a TVA. DAPI (blue) marks nuclei, while aPKC, PKCλ/ι and PKCζ are shown in yellow, green and magenta, respectively. The top panel shows the merged image, with individual fluorescence channels displayed below. Insets show magnified views of representative tubular and villous epithelial regions, as indicated by the red boxes. Scale bars, as indicated. **(H, I)** Patch-level expression of selected stromal (**H**) and immune-related (**I**) genes across increasing villous-score quantile bins. Patches containing at least five cells were retained; values represent mean expression within each bin after row-wise z-score scaling.

**Supplementary Figure 6.**
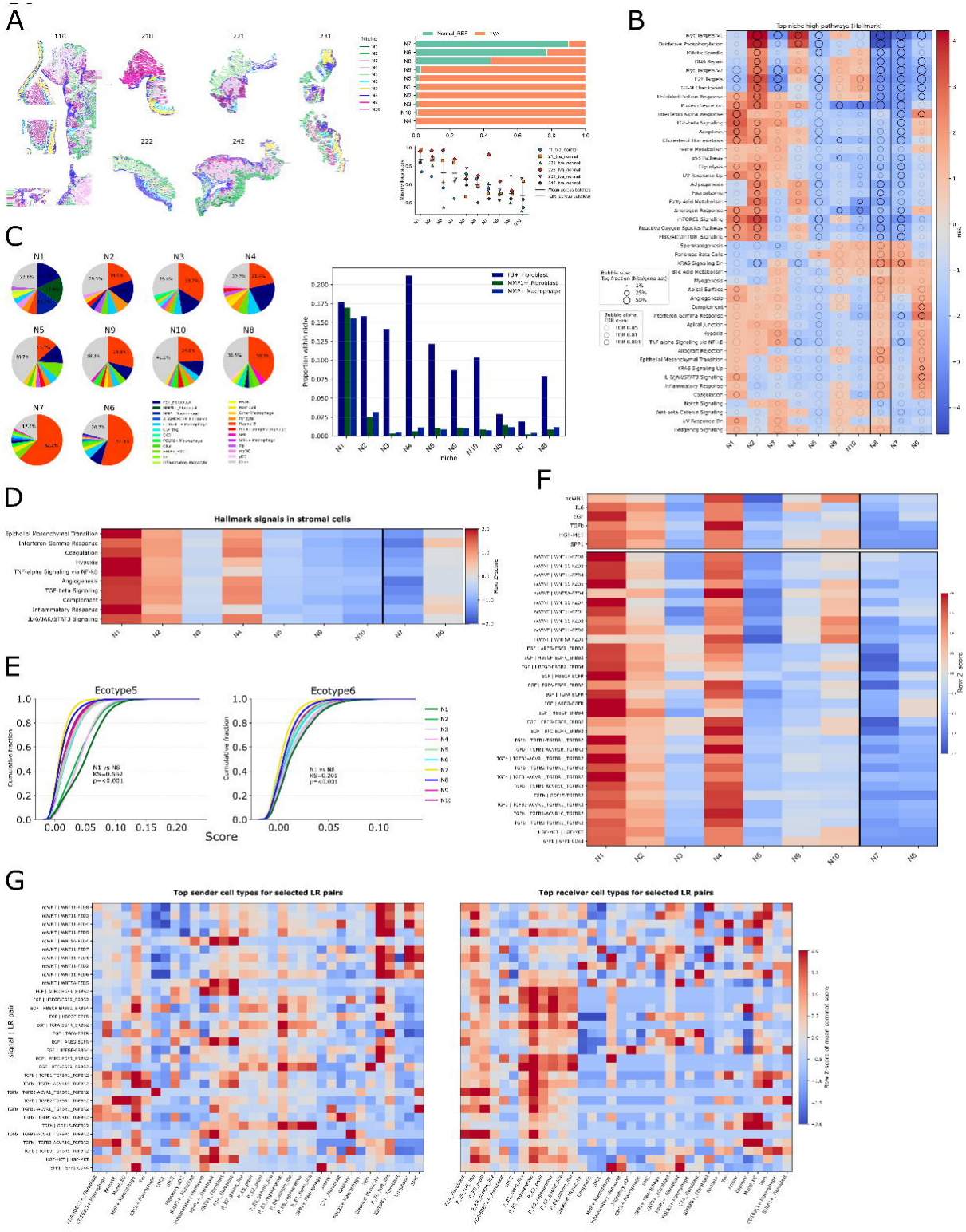
Spatial niches and intercellular signaling along the tubular–villous axis. **(A)** Spatial distribution and architectural association of recurrent niches across TVA and reference samples. Niches are shown across individual tissues together with their sample composition and mean regional villous scores. **Bottom left**, proportion of cells from TVA and normal-reference tissues in each niche. **Bottom right**, sample-level mean villous scores for each niche; horizontal lines indicate niche-level means. **(B)** Hallmark pathway enrichment in epithelial cells from each spatial niche. Niches are compared with the remaining epithelial compartment. Color indicates the normalized enrichment score, bubble size indicates the fraction of gene-set members contributing to the enrichment, and bubble transparency indicates the FDR-adjusted q value. **(C)** Stromal and immune composition across spatial niches. **Left**, overall non-epithelial composition. **Right**, abundance of selected remodeling-associated populations, including F3+ fibroblasts, MMP1+ fibroblasts and MMP+ macrophages. **(D)** Stromal Hallmark pathway activity across spatial niches ordered along the tubular–villous axis. Values are row-wise z-scored. **(E)** Distribution of microenvironmental ecotype scores across spatial niches. Ecotype signatures were scored in lesion microenvironmental cells. Empirical cumulative distribution functions show the cell-level score distributions within each niche. Ecotypes 5 and 6 are shown. Displayed P values compare N1 and N8 using two-sample Kolmogorov–Smirnov tests. **(F)** COMMOT-inferred signaling activity across spatial niches ordered along the tubular–villous axis, using precomputed COMMOT scores from Crowell et al.^34^. Pathway-level activity and representative ligand–receptor interactions are shown for selected signaling programs identified in the single-cell and spatial analyses. COMMOT scores were averaged within each spatial niche and row-wise z-scored. **(G)** Predicted sender and receiver populations for selected COMMOT ligand–receptor interactions. Mean sender or receiver activity is shown across selected epithelial, stromal, myeloid, vascular and immune populations after row-wise z-score scaling.

**Supplementary Figure 7.**
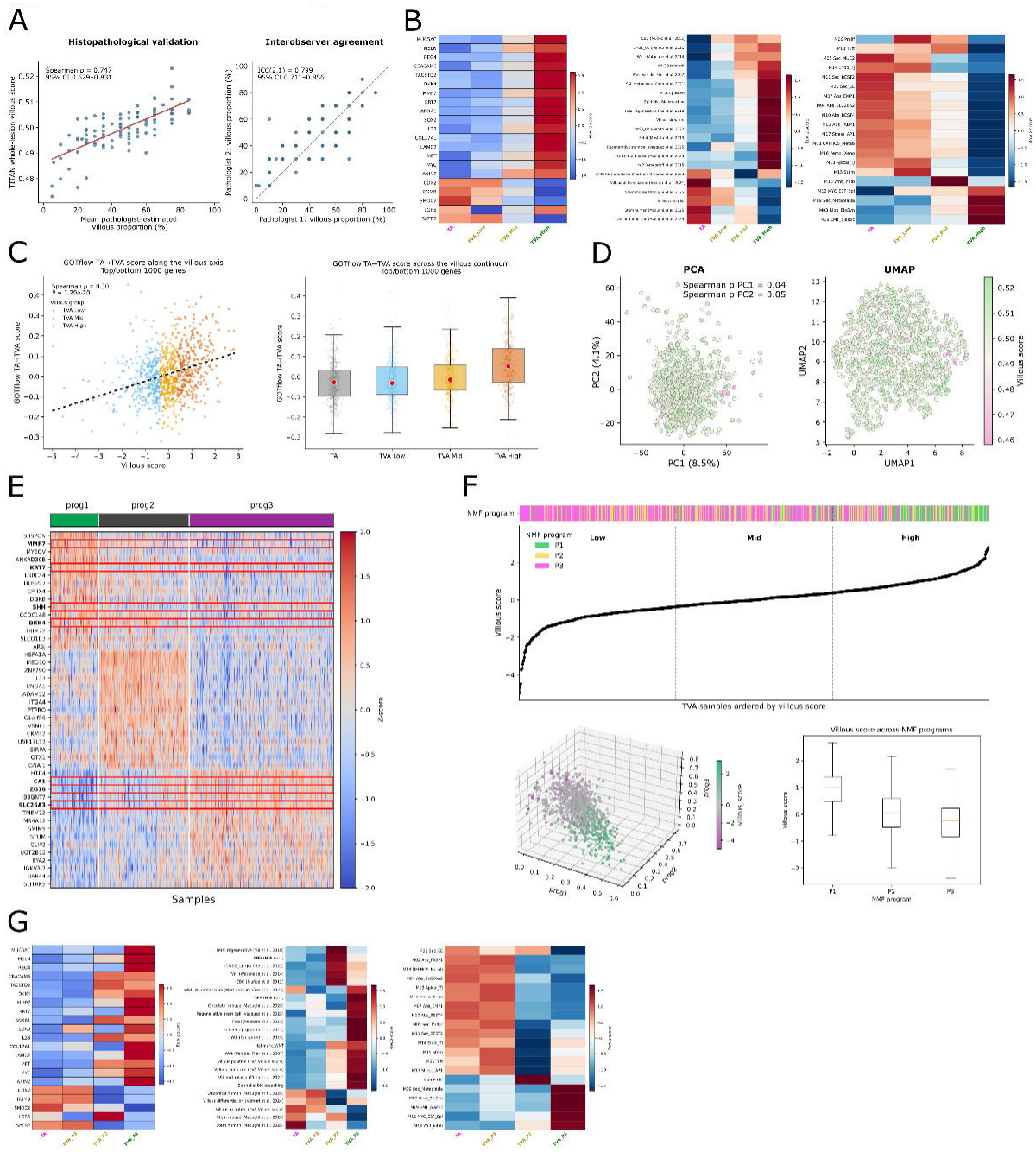
Histopathological validation and transcriptional organization of whole-lesion villous architecture. **(A)** Histopathological validation of the TITAN-derived whole-lesion villous score in 100 randomly selected TVAs. **Left**, correlation between TITAN scores and mean pathologist-estimated villous proportions, assessed using Spearman correlation. **Right**, interobserver agreement in estimated villous proportions, assessed using a two-way random-effects, absolute-agreement intraclass correlation coefficient [ICC(2,1)]. The dashed diagonal indicates equality. Ninety-five percent confidence intervals were estimated using 4,000 lesion-level bootstrap resamples. **(B)** Epithelial gene expression and transcriptional programs across increasing villous architecture. TVAs were divided into low-, intermediate- and high-villous groups by tertiles of the whole-lesion villous score. **Left**, mean expression of selected epithelial genes in TA (n = 420) and the three TVA groups (n = 909). **Middle**, median activity of selected epithelial transcriptional signatures across the same groups. **Right**, median activity of single-cell-derived Hotspot modules. Values are shown after row-wise z-score scaling. **(C)** GOTFlow-derived TA-to-TVA transcriptional score in the bulk cohort. **Left**, Spearman association between the continuous whole-lesion villous score and the GOTFlow TA-to-TVA score among TVAs. Points represent individual TVAs, the line indicates the linear regression fit, and Spearman correlation is shown. **Right**, score distributions across TA (n = 420) and low-, intermediate- and high-villous TVA groups (909 TVAs in total). The score was derived from the top and bottom 1,000 TA-to-TVA GOTFlow genes. **(D)** Global transcriptional variation across 909 TVAs. PCA and UMAP plots are colored by continuous villous score; Spearman correlations between villous score and the first two principal components are indicated. **(E)** Expression of villous-associated genes across NMF-defined TVA groups. Samples are ordered according to their dominant NMF program and expression is shown after row-wise z-score scaling. **(F)** Relationship between NMF programs and whole-lesion villous score. **Top**, NMF assignments across samples ordered by villous score. **Bottom left**, distribution of samples according to NMF program weights, colored by villous score. **Bottom right**, villous-score distributions across P1–P3; P1 shows the highest scores, P3 is more strongly represented toward the lower-villous end. **(G)** Epithelial gene expression and transcriptional programs across TA (n = 420) and TVA NMF groups (909 TVAs in total). **Left**, selected epithelial genes. **Middle**, epithelial transcriptional signatures. **Right**, Hotspot module activity. Values are shown after row-wise z-score scaling.

**Supplementary Figure 8.**
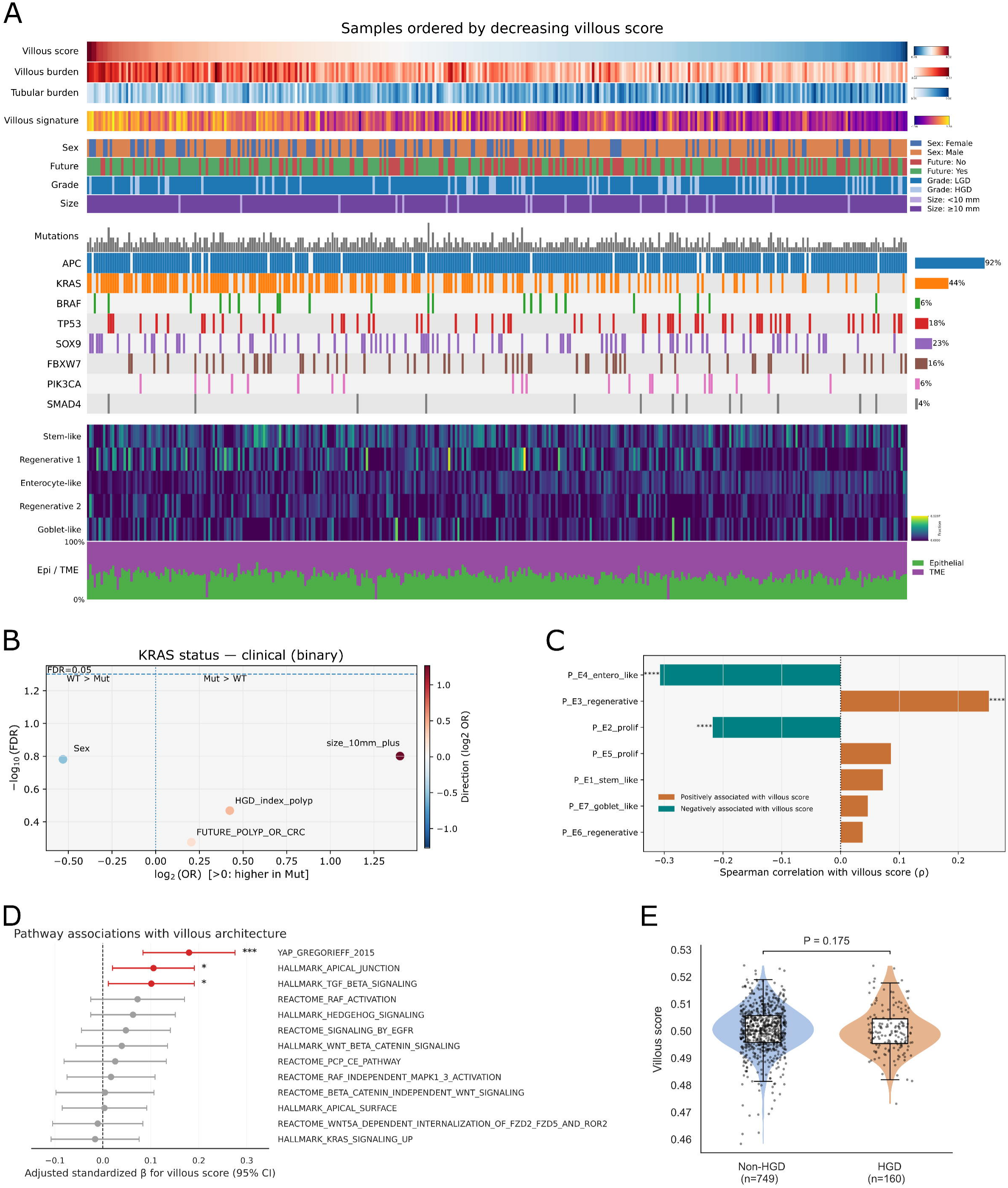
Genetic, pathway and clinicopathological correlates of whole-lesion villous architecture. **(A)** Molecular and clinicopathological features across the 359 TVAs with available somatic mutation data, ordered by decreasing whole-lesion villous score. Top tracks show whole-lesion villous score, patch villous score-derived villous and tubular burden, and the villous transcriptional signature, followed by the clinicopathological features. Recurrent somatic alterations are shown in the middle, with mutation frequencies indicated at right. Bottom heatmaps show deconvolved epithelial-state proportions and the relative epithelial and tumor-microenvironmental composition across samples. **(B)** Associations between KRAS mutation status and selected binary clinicopathological features; effect sizes are shown as log_₂_ odds ratios (ORs), with positive values indicating enrichment in KRAS-mutant lesions. The y axis shows −log_₁₀_(FDR), and color indicates the direction and magnitude of the log_₂_ OR. Associations were assessed using two-sided Fisher’s exact tests. The horizontal dashed line indicates FDR = 0.05. **(C)** Associations between whole-lesion villous score and deconvolved epithelial programs; effect sizes are shown as Spearman correlation coefficients (ρ), with positive values indicating enrichment toward higher villous scores and negative values toward lower villous scores. **(D)** Associations between selected pathway activities and villous architecture. Pathway activity was estimated from bulk transcriptomic data using ssGSEA. Villous score and pathway activity were standardized before model fitting. Each pathway was evaluated in a separate multivariable linear regression model adjusted for KRAS mutation status and clinicopathological covariates. Points indicate standardized regression coefficients (β), and error bars indicate 95% confidence intervals. **(E)** Whole-lesion villous scores in TVAs with and without high-grade dysplasia (non-HGD, n = 749; HGD, n = 160). Violin plots show score distributions and box plots show the median and interquartile range, with individual lesions overlaid. Groups were compared using a two-sided Mann–Whitney U test.

## Methods and General Procedures

### Histopathological classification and sample selection

For the INCISE cohort, the histological classification of TAs and TVAs was obtained from the existing cohort annotations. For samples included in the single-cell and spatial transcriptomic analyses, histological diagnoses were established according to WHO criteria and subsequently reviewed by pathologists. Quantitative regional and whole-lesion villous scores were calculated independently of these diagnostic classifications to assess architectural heterogeneity within TVA.

### Tissue collection and single-cell RNA sequencing

The study was approved by the institutional review boards of Commissie Medische Ethiek UZ KU Leuven/Onderzoek (approval no. S66460 and S63391). Tumor, polyp, and adjacent normal tissue samples were collected for single-cell RNA sequencing (scRNA-seq). Tissue samples were rinsed with PBS and minced into fragments of <1 mm³. Minced tissue was transferred to a digestion solution containing Collagenase P (Roche), DNase I (Roche), and DMEM (Thermo Fisher Scientific), and incubated at 37 °C for 15 minutes with intermittent shaking every 5 minutes. Following digestion, samples were vortexed for 10 seconds and mechanically dissociated by pipetting for 1 minute. Cell suspensions were filtered through a 40 µm nylon mesh (Thermo Fisher Scientific) and diluted with 30 ml PBS. After centrifugation at 400 × g for 5 minutes at 4 °C, the supernatant was discarded. Cell pellets were resuspended in RBC lysis solution (Roche) and incubated for 5 minutes at room temperature, followed by a second centrifugation at 400 × g for 5 minutes at 4 °C. The resulting cell pellet was resuspended in PBS containing BSA (Invitrogen) and filtered using a 40 µm Flowmi Tip Strainer (Fisher Scientific) to remove debris. Single-cell suspensions were loaded onto Chromium Chip G according to the manufacturer’s instructions. Libraries were prepared using the Chromium Single Cell 5′ v1.1 kit and sequenced on the NovaSeq 6000 platform. Raw sequencing data were processed using CellRanger (v6.0.2).

### Pre-processing and quality control of scRNA-seq data

The raw gene expression matrix was processed using Scanpy (v1.9.8). Cells with fewer than 250 or more than 6,500 detected genes, as well as those with mitochondrial gene content exceeding 20%, were excluded. Doublets were identified and removed using scDblFinder (v1.16.0). Following quality control, the expression matrix was normalized, and highly variable genes were selected using the standard Scanpy workflow.

### Identification of (pre-)malignant epithelial cells

Copy number variation (CNV) profiles of epithelial cells were inferred using infercnvpy (v0.5.0). In parallel, CopyKAT was applied to classify cells based on large-scale chromosomal alterations. Normal colon epithelial cells from the same patient were used as a reference to infer aneuploidy in polyp and tumor samples. Epithelial cells exhibiting CNV patterns consistent with aneuploidy were classified as (pre-)malignant and retained for downstream analyses.

### Dimensionality reduction and visualization

Dimensionality reduction and visualization were performed using two complementary approaches: a gene expression–based approach with batch correction using Harmony, implemented via the Scanpy external module, and a regulon activity–based approach derived from AUCell scores. For the gene expression–based approach, principal component analysis (PCA) was computed on normalized expression data using 50 components, followed by batch correction using Harmony. For the regulon-based approach, PCA was applied to the regulon activity matrix generated by AUCell. These low-dimensional representations were used for downstream visualization and clustering.

### Cell clustering, differential gene analysis, and annotation

Cell clustering was performed using the Leiden algorithm implemented in Scanpy. A k-nearest neighbor (KNN) graph was constructed based on distances in the principal component space of Harmony-corrected data to account for batch effects. Clustering was performed separately for different epithelial and non-epithelial populations, with resolutions selected for each compartment.

Differential gene expression analysis for each cluster was performed using the Wilcoxon rank-sum test with Benjamini–Hochberg correction, implemented via scanpy.tl.rank_genes_groups. Cluster annotation was based on differentially expressed genes together with established marker genes.

Using this approach, epithelial cells were annotated into 28 cell types spanning normal colon, polyp, and tumor states, using Leiden resolutions of 2.0, 1.0 and 1.5, respectively. The same workflow was applied to non-epithelial compartments for finer cell subtype annotation, with resolutions of 1.5 for fibroblasts, 0.8 for CD4 T cells, 0.5 for endothelial cells, B cells, CD8 T cells and macrophages, 0.4 for monocytes, and 0.3 for neutrophils and dendritic cells.

CDX2–MUC5AC expression analysis. A cell-level relative MUC5AC expression index was calculated as MUC5AC/(CDX2 + MUC5AC + 10^⁻^). Index values were averaged across pooled TA and TVA cells within each epithelial state or separately within each donor. Donor-level differences between TA and TVA were assessed using a two-sided Mann–Whitney U test. Mean CDX2 and MUC5AC expression levels were additionally calculated for individual donors and pooled epithelial states and visualized as two-dimensional scatter plots.

### Gene signature curation and scoring

Gene signatures representing fetal/regenerative, oncofetal, YAP-associated, metaplastic, iCMS2/iCMS3, crypt-base columnar/stem and WNT-associated epithelial states were curated from previously published studies. These included signatures derived from Yui et al.^38^, Mzoughi et al.^39^, Mustata et al.^40^, Gregorieff et al.^41^, Martinez-Ordoñez et al.^42^, Vasquez et al.^43^, Chen et al.^7^, Vemuri et al.^47^, Joanito et al.^36^, Muñoz et al.^44^, Van der Flier et al.^45^ and Watanabe et al.^46^. The intestinal villus differentiation signature was included as a reference for physiological small-intestinal differentiation, rather than as a direct measure of adenomatous villous architecture. The epithelial basement membrane (BM) breaching-associated signature was manually curated to capture transcriptional features related to epithelial–stromal interface remodeling. Additional gene sets representing MSigDB Hallmark WNT, TGF-β and Hedgehog signaling were included to examine local signaling activity. Villous-positive and villous-negative programs were derived internally from the present TVA cohort as described below. The complete gene lists are provided in Table S2. Gene signature scores were computed at the single-cell level for scRNA-seq and CosMx data using sc.tl.score_genes. Bulk transcriptomic signature scoring is described in the corresponding Methods section below.

### GOTFlow

To characterize molecular changes associated with hypothesized transitions between lesion types, epithelial single-cell transcriptomes were aggregated within each donor to generate donor-level pseudobulk profiles, which were analyzed using graph-constrained optimal transport flow estimation (GOTFlow)^35^. For gene-level analysis, each donor was represented by the 5,000 most highly variable genes. For signature-level analysis, cell-level signature scores were averaged within each donor to generate a donor-by-signature feature matrix. For module-level analysis, cell-level Hotspot module scores were similarly averaged within each donor to generate a donor-by-module feature matrix. Donors were assigned to one of five states: Normal, tubular adenoma (TA), tubulovillous adenoma (TVA), iCMS2 tumor or iCMS3 tumor.

We specified an a priori directed graph in which the five biological states formed the nodes and edges represented permitted transcriptional transitions: Normal→TA, Normal→TVA, TA→TVA, TA→iCMS2, TA→iCMS3, TVA→iCMS2 and TVA→iCMS3. GOTFlow therefore does not infer the progression graph itself, but estimates molecular flow only along these predefined routes.

Features were standardized and projected into a PCA-derived transport space. For each permitted edge, GOTFlow used unbalanced optimal transport to match each source donor to a weighted combination of molecularly compatible donors in the target state. The resulting displacement provided a donor-specific estimate of the molecular changes associated with that transition and was aggregated across donors to identify features that consistently increased or decreased along each route. Unlike conventional differential analysis, which compares average feature levels between groups, GOTFlow estimated changes between locally matched donors within the joint multivariate feature space. For source states with more than one permitted destination, GOTFlow compared the relative transport compatibility of the alternative routes for each donor. Donor-level bootstrap support was defined as the proportion of valid bootstrap fits in which a given destination was preferred for that donor. Thus, a donor-level bootstrap support of 0.70 for TA→TVA indicates that TVA was the preferred destination for that individual TA donor in 70% of valid bootstrap fits. To summarize support at the source-state level, the proportion of resampled source donors preferring each destination was calculated within each valid bootstrap replicate. The support row beneath each heatmap displays the mean of these proportions across valid bootstrap replicates. Accordingly, a mean bootstrap support of 0.70 for TA→TVA indicates that, on average across valid bootstrap resamples, TVA was the preferred destination for 70% of resampled TA donors. Because bootstrap support reflects the relative preference among permitted outgoing routes, values from source states with different sets of destinations should not be interpreted as directly comparable measures of transcriptional similarity. Rather, they identify the molecular changes and transition routes most compatible with the observed molecular landscape at both the individual-donor and source-state levels.

### Identification and analysis of autocorrelated gene modules

Autocorrelated gene modules were identified using the Hotspot framework (v1.1.1) with a negative binomial model. Genes with significant local autocorrelation (FDR < 0.05) were ranked by Z-score, and the top 1,500 genes were retained. Pairwise local gene–gene correlations were computed to generate a local correlation matrix, from which co-expression modules were identified using the create_modules function (minimum gene threshold = 30, FDR < 0.05). Module activity scores were calculated at the single-cell level using scanpy.tl.score_genes. For donor-level analyses, cell-level module scores were averaged within each donor. Modules were functionally annotated based on their representative genes and enrichment of MSigDB Hallmark pathways.

Differences in module activity between cancer and normal donors were assessed using two-sided Mann–Whitney U tests, with P values adjusted using the Benjamini–Hochberg false discovery rate (FDR) procedure. To evaluate module dynamics across lesion progression, module scores were compared across Normal, TA, TVA, and Tumor stages. Overall differences were assessed using the Kruskal–Wallis test, and effect sizes were estimated using Cohen’s d between Normal and Tumor stages.

Module enrichment across epithelial cell states was further evaluated using preranked gene set enrichment analysis. For each epithelial group, genes were ranked using scanpy.tl.rank_genes_groups with the Wilcoxon rank-sum test (each group versus all others). Enrichment analysis was performed using GSEApy prerank with 1,000 permutations. For each module–group pair, normalized enrichment scores (NES), enrichment scores (ES), nominal P values, Benjamini–Hochberg-adjusted q values, and leading-edge genes were recorded.

### CDX2/MUC5AC/MUC2/CD8 immunohistochemistry

The study was approved by the institutional review boards of Commissie Medische Ethiek UZ KU Leuven/Onderzoek (approval no. S66460). Multiplex immunohistochemistry (IHC) was performed on TA, TVA, and SSL tissue samples using the DISCOVERY ULTRA automated staining platform to enable simultaneous visualization of CDX2, MUC5AC, MUC2, and CD8. Formalin-fixed paraffin-embedded tissue sections were deparaffinized and subjected to heat-induced antigen retrieval using Cell Conditioning 1 (CC1) at 100 °C, followed by rinsing in reaction buffer. Endogenous peroxidase activity was blocked before antibody staining. Sequential rounds of immunostaining were performed using primary antibodies against CDX2 (BioGenex, MU392A, 1:100), MUC5AC (Cell Signaling, 61193, 1:800), MUC2 (Santa Cruz Biotechnology, SC-515032, 1:400), and CD8 (DAKO, M7103, 1:100), each incubated for 60 minutes at 37 °C. Marker-specific detection was performed using the corresponding HRP- or alkaline phosphatase (AP)-based detection systems, followed by chromogenic visualization with DISC Purple for CDX2, Green substrate for MUC5AC, DISCOVERY Yellow for MUC2, and DAB for CD8. Between selected staining rounds, heat-mediated antibody denaturation was performed using Cell Conditioning 2 (CC2) at 100 °C for 8 minutes to minimize interference from previously applied antibodies. Sections were counterstained with hematoxylin, dehydrated, and mounted. Stained slides were subsequently imaged using light microscopy for assessment of marker expression and spatial localization.

### CDX2/MUC5AC multiplex immunohistochemistry quantification

Quantitative analyses focused on MUC5AC and CDX2 to assess gastric/metaplastic differentiation and intestinal epithelial identity, respectively. MUC2 and CD8 were included to provide additional tissue context but were not quantitatively analyzed. Tubular and villous regions within each TVA were identified based on glandular architecture in the corresponding histological sections. Multiplex immunostaining was evaluated in randomly selected 0.25 mm² square regions of interest (ROIs), with CDX2 and MUC5AC assessed within the same ROIs. Epithelial staining intensity was classified as negative, weak, moderate or strong, and H-scores were calculated as (0 × % negative) + (1 × % weak) + (2 × % moderate) + (3 × % strong), ranging from 0 to 300. Immunostaining was independently assessed by two blinded pathologists. ROI-level scores were summarized within each histological region for each pathologist, and the mean of the two region-level scores was used for group comparisons.

Independent groups were compared using two-sided Mann–Whitney U tests, whereas paired TVA tubular and villous regions were compared using two-sided Wilcoxon signed-rank tests. P values were adjusted using the Benjamini–Hochberg method across six comparisons per marker. Interobserver agreement was assessed separately for CDX2 and MUC5AC within TA, TVA and SSL using a two-way random-effects, absolute-agreement intraclass correlation coefficient [ICC(2,1)]. Ninety-five percent confidence intervals were estimated using 4,000 case-level bootstrap resamples, preserving paired tubular and villous regions from the same TVA.

### Pseudotime analysis

Pseudotime analysis was performed using the Palantir framework (v1.3.1) to infer transcriptional relationships among epithelial states in colorectal polyp epithelium. The rare epithelial cluster P_E9_tuft_like was excluded prior to analysis. Trajectory inference was conducted on the Harmony-corrected low-dimensional representation (X_pca_harmony). Diffusion maps were computed using 5 diffusion components, followed by construction of a multiscale diffusion space. Gene expression values were denoised using MAGIC imputation for downstream visualization and trend analysis. The starting cell was defined as the cell with the highest LGR5 expression, representing the stem-like origin (P_E1_stem_like population). Palantir was run with 500 waypoints, and terminal states were inferred automatically and annotated based on epithelial state identities. Branch assignment was performed using Palantir branch probability modeling, and cells were assigned to lineage branches based on probability thresholds. Pseudotime values and lineage trajectories were projected onto the UMAP embedding. Gene expression dynamics along pseudotime were analyzed using MAGIC-imputed values, and branch-specific trends were computed for downstream characterization.

### Gene set enrichment analysis

Differential expression analysis between P_E3_regenerative and P_E1_stem_like epithelial cells was performed using scanpy.tl.rank_genes_groups with the Wilcoxon rank-sum test. P_E3_regenerative cells were defined as the test group and P_E1_stem_like cells as the reference group. Differentially expressed genes were extracted using sc.get.rank_genes_groups_df, and P values were adjusted using the Benjamini–Hochberg procedure.

Genes were ranked according to the Wilcoxon test statistic, and preranked gene set enrichment analysis (GSEA) was performed using GSEApy (v1.1.9) with 1,000 permutations. Enrichment was evaluated against Gene Ontology Biological Process (GO Biological Process 2021), MSigDB Hallmark (2020), and KEGG (2021 Human) gene set collections. Pathways with false discovery rate (FDR)-adjusted q values < 0.05 were considered significantly enriched.

To incorporate external epithelial annotations, single-sample gene set enrichment analysis (ssGSEA) was performed using an external colorectal polyp single-cell reference dataset^7^. Cell-type-specific gene signatures were derived from the reference dataset using scanpy.tl.rank_genes_groups (Wilcoxon test), retaining significantly upregulated genes (adjusted P < 0.05, logFC > 0.25; up to 100 genes per cell type). These gene sets were scored in the query epithelial dataset using gseapy.ssgsea, generating normalized enrichment scores (NES) at the single-cell level. Scores were aggregated within each epithelial state and scaled across cell types for downstream visualization and comparison.

### Regulon network inference

Regulon analysis was performed using the SCENIC workflow (pySCENIC v0.12.1) on epithelial cells from normal colon and colorectal polyps (TA and TVA). Gene filtering was performed by retaining highly variable genes together with a curated list of human transcription factors (TFs). TF–target gene relationships were inferred using GRNBoost2 to construct weighted gene co-expression networks. These networks were subsequently pruned using cisTarget with an hg38 RefSeq r80 motif-ranking database covering ±10 kb around transcription start sites, yielding high-confidence regulons. Regulon activity was quantified at the single-cell level using the AUCell algorithm, resulting in a regulon activity matrix that was used for downstream dimensionality reduction, visualization, and comparison across epithelial subpopulations.

### Cross-species projection of the mouse APC+KRAS-associated transcriptional program

Published mouse epithelial scRNA-seq data (GSE280631) were used to derive an APC+KRAS-associated transcriptional program. Seven mouse samples were included (four APC and three APC+KRAS), with each mouse treated as an independent biological replicate. Gene expression was averaged across epithelial cells within each mouse to generate pseudobulk profiles. The 1,500 genes with the highest variance across mouse-level profiles were selected after excluding mitochondrial, ribosomal and hemoglobin-related genes. An ElasticNet logistic regression model was trained to distinguish APC+KRAS from APC samples using standardized expression values, balanced class weights, an L1 ratio of 0.2 and a regularization parameter of C = 1.0. The resulting nonzero coefficients defined an APC+KRAS-associated transcriptional program. Mouse genes were mapped to human genes using one-to-one orthologs obtained through Ensembl BioMart. Coefficients corresponding to genes detected in the human dataset were retained and used to calculate weighted transcriptional scores in human polyp epithelial cells. Normal and tumor epithelial populations were excluded from this projection. Human gene expression was standardized across the included polyp epithelial cells, and coefficient-weighted scores were normalized by the sum of absolute coefficient weights. Mean scores were then calculated for each annotated polyp epithelial state to assess relative alignment with the mouse APC+KRAS-associated program.

### Transcriptional relationships between polyp and tumor epithelial states

Epithelial cells were aggregated by annotated epithelial state to generate state-level pseudobulk expression profiles, retaining states represented by at least 20 cells. To focus the comparison on state-discriminating transcriptional features, marker genes were identified for each epithelial state using the Wilcoxon rank-sum test, and the top 1,000 ranked genes from each state were combined to generate a union marker set. Pairwise Pearson correlations were calculated between state-level pseudobulk profiles across this marker set, and transcriptional distance was defined as 1 − Pearson correlation. Classical multidimensional scaling was then applied to the resulting distance matrix to visualize transcriptional relationships among polyp and tumor epithelial states. To quantify the proximity of individual polyp states to tumor epithelium, a tumor expression centroid was calculated by averaging pseudobulk profiles across all tumor epithelial states, and the correlation distance between each polyp epithelial state and this centroid was calculated.

### Deconvolution-based characterization of tumor epithelial states in bulk colorectal cancer cohorts

The colorectal cancer microarray dataset GSE39582^33^ (Affymetrix HG-U133 Plus 2.0, GPL570) was downloaded and processed using GEOparse (v2.0.4). Probe annotations were mapped to gene symbols after removing ambiguous mappings, probes mapping to multiple genes, and control probes. For genes with multiple probes, the probe with the highest median absolute deviation (MAD) across samples was retained, and expression values were collapsed to gene-level resolution. Clinical metadata were extracted, and survival information, including overall survival (OS) and relapse-free survival (RFS) times and events, was harmonized. Processed expression matrices and quality control metrics were retained for downstream analyses.

To construct a balanced single-cell reference, up to 200 cells per epithelial state were randomly sampled. Log2-transformed gene-level expression values from GSE39582 were used as the target matrix. Cell-type proportions were estimated using the Bisque method as implemented in omnideconv::deconvolute (v1.0.7), with single-cell count matrices annotated by cell state and sample identity to generate pseudobulk reference profiles. Bulk samples were then deconvolved using Bisque, and each patient was assigned to a dominant tumor epithelial state defined by the highest estimated cell-type proportion. Relapse-free survival (RFS) was used as the primary endpoint. Kaplan–Meier survival curves were generated according to dominant tumor epithelial state, and overall differences were assessed using multigroup log-rank tests. Pairwise log-rank comparisons were performed with P values adjusted using the Benjamini–Hochberg false discovery rate (FDR) procedure. Tumor states represented by fewer than 20 samples were excluded. Univariable Cox proportional hazards models were fitted for each tumor cell state using estimated cell-type abundance as a continuous variable. Hazard ratios (HRs) and 95% confidence intervals (CIs) were estimated after scaling each variable by its interquartile range (IQR); when the IQR was zero, the standard deviation was used. Analyses were restricted to samples with available survival data, positive follow-up time, and cell states with at least 10 events.

### Ecotype inference from single-cell data

Non-negative matrix factorization (NMF) was applied to a donor-by-cell-type composition matrix generated from the single-cell RNA-sequencing data. Epithelial cells were excluded, and the relative abundances of the remaining stromal and immune cell types were calculated within each normal, TA, TVA, and tumor donor. NMF was performed across a range of component numbers (*k*), and the optimal solution was selected by jointly considering clustering stability and reconstruction performance. Stability was quantified using the mean adjusted Rand index (ARI) across 20 independent runs, whereas reconstruction performance was evaluated using R² and the incremental gain in R² (ΔR²) between consecutive values of *k*. Based on these criteria, a six-component solution (k = 6) was selected, yielding six microenvironmental ecotypes. The final decomposition generated ecotype-specific cell-type composition profiles and corresponding ecotype weights for each donor, with donors assigned according to their dominant ecotype. To derive ecotype-associated gene signatures, normalized mean expression profiles were calculated for each stromal and immune cell type and combined using the corresponding NMF-derived cell-type weights to estimate an expression profile for each ecotype. Genes were ranked based on predicted ecotype expression and specificity relative to the other ecotypes, and the top 200 genes were retained as the signature for each ecotype after excluding lowly expressed and housekeeping-related genes.

### Cell–cell communication analysis

Cell–cell communication analysis was performed using CellChat to compare inferred ligand–receptor signaling between TA and TVA samples. Processed single-cell RNA-seq data were subsampled to polyp samples, including annotated epithelial, fibroblast, vascular, smooth muscle/pericyte, monocyte, macrophage, and dendritic cell populations. Cell identities were defined using the final cell-type annotation. TA and TVA samples were analyzed separately using the human CellChat ligand–receptor database. For each lesion type, overexpressed genes and ligand–receptor interactions were identified, communication probabilities were computed, and interactions involving cell groups with fewer than 10 cells were filtered out. Pathway-level communication probabilities were then aggregated to estimate global signaling activity. To compare TA and TVA, CellChat objects were merged after alignment of shared cell-type labels. Pathway-level information flow was used to compare overall signaling activity between lesion types. Pathways showing higher inferred activity in TVA and related to stromal remodeling, inflammation, and epithelial plasticity were selected for visualization, including non-canonical WNT, TGF-β-related signaling, HGF–MET, EGF-family, APOE–TREM2, SPP1–CD44/integrin, IL6–IL6R/IL6ST, and PLAU–PLAUR signaling. For individual ligand–receptor pairs, significant interactions were extracted and communication strength was summarized as the total inferred probability across sender–receiver cell-type combinations. Ligand and receptor expression was visualized using dot plots, and TA–TVA differences in interaction strength were shown using dumbbell plots.

### Supervised villous–tubular scoring from annotated regions

This study utilized digitized whole-slide images (WSIs) derived from scanned hematoxylin and eosin (H&E)-stained colorectal polyp specimens collected through the Integrated Technologies for Improved Polyp Surveillance (INCISE) collaborative. Tissue samples originated from polypectomies performed within the Scottish Bowel Screening Program (BSP) in NHS Greater Glasgow and Clyde between 2009 and 2016. The cohort comprised patients who subsequently underwent one or more surveillance colonoscopies between 6 months and 6 years following the index procedure. Ethical approval for the study was granted by the West of Scotland Research Ethics Committee (22/WS/0020). Under this ethical framework, hematoxylin and eosin (H&E)–stained whole-slide images (WSIs) of TVA from the INCISE cohort were obtained under a Collaboration and Data Transfer Agreement (U21705) between the University of Glasgow (UoG) and KU Leuven (KUL).

A supervised patch-based model was developed to quantify villous versus tubular architecture in TVA whole-slide images using expert-annotated tubular, villous and neutral regions. Fifty slides from the INCISE TVA cohort were selected, approximately evenly distributed across predominantly tubular, mixed and predominantly villous cases. Slides were non-exhaustively annotated in QuPath with regions labeled as tubular (−1), villous (+1) or neutral (0). Neutral regions included normal epithelium, stroma and other tissue not informative for tubular–villous classification.

A pretrained CONCH v1.5 foundation model was used as the backbone encoder, followed by a lightweight classification head comprising a single transformer block and a fully connected multilayer perceptron that produced a scalar score for each patch^78^. The model was trained end-to-end. The CONCH backbone was frozen during the initial training epochs and subsequently unfrozen to allow task-specific fine-tuning.

Whole-slide images were divided into overlapping 224 × 224-pixel patches with an overlap of 112 pixels at a resolution of 2.0 µm per pixel. This relatively coarse resolution provided a wider field of view for capturing tissue-level architectural features. Patches were included in training when more than 75% of their area overlapped with an annotated region. Strong data augmentation was applied during training to improve robustness to appearance variation and encourage reliance on structural tissue features^79^.

For each image patch *x*, the model produced a continuous score *f(x)*, with negative values indicating more tubular-like architecture and positive values indicating more villous-like architecture. A threshold of zero was used for binary classification of tubular and villous patches. Model performance was evaluated on annotated tubular and villous patches from a held-out subset of slides; neutral patches were excluded from this evaluation. The model achieved an area under the receiver operating characteristic curve of approximately 0.98.

The trained model was further evaluated on H&E sections matched to six independent CosMx TVA samples. For each patch, the proportions of patch area overlapping pathologist-annotated tubular and villous regions were calculated. Patches were classified as tubular or villous when at least 50% of the annotated area corresponded to one category, with patches meeting both criteria or neither criterion excluded. Predicted continuous villous scores were compared with these annotations using receiver operating characteristic (ROC) analysis, pooling eligible patches across all six samples. The resulting area under the curve (AUC) was 0.891.

### Xenium experiment

Xenium assays were performed using two different gene panels. A first gene panel consisted of the 322-gene Human Colon Gene Expression panel (10x Genomics, 1000642) supplemented with a 100-gene custom add on panel, 2KBKEU. The second gene panel constitutes a custom 480-gene panel, WK66BY. The TA sample was profiled using the 422-gene panel (2KBKEU), whereas the normal colon sample and both TVA samples were profiled using the 480-gene panel (WK66BY). The four Xenium samples were obtained from different donors. Tissue sections (5 µm) were mounted on 10x Genomics Xenium slides and dried overnight at room temperature, followed by 3 hours at 42 °C and subsequent storage in a desiccator at room temperature. Slides were processed within two days by performing deparaffinization and decrosslinking following the Xenium In Situ FFPE Tissue Preparation Handbook (CG000578 – Rev. F). Probe hybridization, ligation, amplification, cell segmentation staining, and autofluorescence quenching were performed according to the Xenium In Situ Gene Expression guide with Cell Segmentation Staining (CG000749 – Rev. B). Slides were subsequently loaded into the 10x Genomics Xenium Analyzer (LISCO, KU Leuven Institute for Single Cell Omics) for automated readout cycles, fluorescent imaging, on-board image pre-processing, signal decoding, and cell segmentation. Samples processed using gene panels 2KBKEU and WK66BY were analyzed using xenium software versions 3.4.1.0 and 4.1.0.0 respectively, and analysis versions xenium-3.3.0.1 and xenium-4.0.2.2 respectively. Output data were exported for downstream off-instrument analysis. Following Xenium processing, slides were subjected to post-Xenium H&E staining according to the Xenium In Situ Gene Expression Post-Xenium Analyzer H&E Staining Protocol (CG000613 – Rev. B). Stained slides were imaged using a custom Nikon system (LISCO) with the following core components: Nikon Eclipse Ni-E Microscope body (Nikon, MBA91000), LED illumination light source (CoolLED, pE-800), RGB CMOS camera (ImagingSource, DFK 33UX264) and 20x/0.75 objective (Nikon, MRD00205).

### Xenium data analysis

Xenium data were processed using Scanpy (v1.9.8). Cell-level quality control was performed based on transcript counts and the number of detected genes, retaining cells with at least five transcripts and three detected genes. Raw counts were preserved, and expression values were normalized to 10,000 counts per cell and log-transformed. Cell clusters generated by the Xenium Ranger pipeline were annotated using differentially expressed genes and established lineage markers. Epithelial, stromal and myeloid populations were identified for subsequent compartment-specific analyses. To examine spatial transcriptional patterns, representative regions of interest (ROIs) with well-preserved tissue morphology were selected from normal colon, TA and two TVA samples. The muscularis mucosae was manually delineated on the corresponding tissue sections, and the shortest distance from each cell centroid to the annotated muscularis mucosae was calculated using spatial coordinates. Epithelial cells and stromal/myeloid cells were analyzed separately. Regional villous scores were obtained by applying the supervised patch-level scoring model to matched H&E images. Xenium cell coordinates were aligned with the corresponding image coordinates, and cells were assigned the villous scores of overlapping image patches. For spatial gradient analysis, cells were grouped into consecutive 50-μm bins according to their distance from the muscularis mucosae. Gene expression was calculated as the mean log-normalized expression of cells within each bin, requiring at least ten cells for a valid measurement. Epithelial genes were evaluated within the epithelial compartment, whereas stromal and myeloid genes were evaluated within their corresponding compartments. To compare expression patterns across samples, mean expression values were standardized to gene-wise Z-scores across the four tissue samples, with each sample contributing equally to the scaling parameters. Z-scoring was used for visualization of spatial expression patterns and was not intended to provide batch-corrected comparisons of absolute expression levels between samples. Genes absent from a sample-specific Xenium panel were treated as unavailable rather than as zero expression. Mean regional villous scores were also calculated within each distance bin to relate transcriptional gradients to local tissue architecture. These analyses were used to visualize epithelial, stromal and myeloid transcriptional organization along the tissue axis.

### In situ Hybridization (RNAscope)

For in situ hybridization (ISH) of human FFPE samples, 5 μm formalin-fixed, paraffin-embedded tissue sections were used. RNAscope was performed on two TVA samples. Sections were baked at 60 °C for 1 hour, followed by deparaffinization in xylene and ethanol. Fluorescent ISH was performed using the RNAscope Fluorescent Multiplex Reagent Kit (Bio-Techne) according to the manufacturer’s instructions. Following target retrieval and protease treatment, sections were hybridized with target-specific probes for 2 hours at 40 °C. Specific probes, including Hs-ANXA1 (465411) and Hs-LGR5-C2 (311021-C2), were obtained from Bio-Techne. Signals were amplified and visualized using TSA-based fluorophores, with Cy3 for ANXA1 and Cy5 for LGR5. Slides were imaged by fluorescence microscopy to assess biomarker expression and spatial localization. Representative images were selected to illustrate the spatial distribution of ANXA1 and LGR5 expression.

### aPKC immunofluorescence staining and image analysis

Multiplex immunofluorescence (mIF) staining for aPKC family members was performed on formalin-fixed, paraffin-embedded (FFPE) human tissue sections using the Opal 3-Plex Manual Detection Kit (Akoya Biosciences, NEL810001KT). Sections were deparaffinized, rehydrated and subjected to antigen retrieval using the kit-supplied pH 6 retrieval buffer, followed by blocking with Protein Block Serum-Free solution (DAKO). Sequential immunostaining was performed using primary antibodies against PKCζ (Proteintech, 26899-1-AP; 1:100, 1 h at room temperature), aPKC (Abcam, ab59364; 1:100, overnight at 4 °C) and PKCλ/ι (BD Biosciences, 610208; 1:100, overnight at 4 °C), diluted in 5% goat serum. Antibody detection was performed using HRP-polymer-based reagents followed by tyramide signal amplification with TSA Plus Cyanine 5 (PKCζ), Opal 570 (aPKC) and Opal 520 (PKCλ/ι). Nuclei were counterstained with Spectral DAPI. Whole-slide fluorescence images were acquired using a PANNORAMIC digital slide scanner (3DHISTECH, Budapest, Hungary) and examined using CaseViewer software (3DHISTECH).

Multiplex immunofluorescence images were obtained from tissue sections adjacent to those used for NanoString CosMx spatial transcriptomics. Because these images came from adjacent sections, they were registered to the ST data and to the adjacent H&E images. Registration used an in-house version of the DeeperHistReg pipeline^80^, modified to support a wider range of whole-slide image modalities and formats. Non-rigid registration was used to align both the H&E and the aPKC/PKCλ/PKCζ images to the ST coordinate space, represented by the ST object’s DAPI mIF image, so that all three modalities shared a common image space. Cell segmentation and broad cell type annotations, including the identification of epithelial cells, were obtained from the publicly available NanoString CosMx spatial transcriptomics dataset^34^ . Only cells inside pathologist-annotated TVA regions were used, and each was assigned to the H&E villus scored patch it overlapped. For the same patches, per-pixel aPKC, PKCλ and PKCζ intensities were filtered for pixels overlapping epithelium segmentations. For each marker, the patch score was the mean intensity over these pixels. Squares with fewer than 20 epithelial pixels were discarded.

### Patch-level gene and signature trend analysis along the villous score gradient

Previously generated and processed whole-transcriptome CosMx spatial transcriptomic data together with paired H&E images from six TVA samples were obtained from Crowell et al.^34^ (10.5281/zenodo.15574384). Details of data generation, quality control and preprocessing are provided in the original study. CosMx spatial coordinates were registered to the corresponding H&E images, allowing the model-derived villous scores to be mapped to spatial transcriptomic data. Spatial single-cell data were aggregated at the patch-level using image patches associated with model-derived villous scores. For each sample, cells were assigned to spatial patches based on their coordinates, and patches containing at least five cells were retained. For each patch, mean gene expression or mean precomputed signature scores were calculated. Patches were ordered according to their villous scores and grouped into 20 quantile bins. For each gene or signature, the average patch-level value within each bin was computed to generate a one-dimensional trend along the villous gradient. Trends were smoothed across adjacent bins using a rolling mean. Values were standardized across bins using row-wise z-score normalization and clipped for visualization. Genes and signatures were reordered based on the position of their peak values along the villous score axis. Results were visualized as heatmaps.

### Spatial neighborhood composition and niche clustering

Spatial neighborhood composition was quantified using a radius-based approach implemented in Squidpy (v1.2.3). Epithelial subtypes were merged into a single “Epithelium” category prior to analysis, while non-epithelial cell types retained their original annotations. Spatial analyses were performed independently for each sample. A spatial neighbor graph was constructed using sq.gr.spatial_neighbors with a fixed radius of 50 μm, yielding a connectivity matrix representing local cell–cell neighborhoods. Neighborhood composition was computed in a cell-centered manner. Cell-type labels were encoded as a one-hot matrix, and neighborhood composition for each cell was obtained by multiplying the connectivity matrix with the one-hot representation. Resulting neighbor counts for each cell-type category were normalized by the total number of neighbors to derive neighborhood frequencies. Neighborhood frequency matrices were computed for each sample and concatenated to generate a combined matrix across all samples. Cell-type categories were harmonized to ensure consistent feature dimensions. K-means clustering (k = 10) was applied to the combined neighborhood frequency matrix to identify spatial niches. Each cell was assigned to a niche based on its neighborhood composition profile.

### Spatial cell type deconvolution

Normal colon and polyp scRNA-seq data were used as a reference to classify and annotate cells in the CosMx dataset (R 4.3.3). The scRNA-seq reference was constructed using raw UMI counts and cell-type annotations, and only genes overlapping with the CosMx gene panel were retained. For the spatial dataset, raw CosMx counts were used as the expression matrix, and cell centroids were used as spatial coordinates. Cell-type deconvolution was performed using SpaceXr (v2.2.1) in doublet mode. The output of SpaceXr provides, for each segmented cell, a probability distribution over reference cell types. The spot_class field represents the predicted compositional mixture for each cell segmentation, while the first_type field indicates the most probable cell-type assignment.

### Niche-specific pathway enrichment analysis

Differential expression analysis was performed for each niche within the epithelial compartment by comparing cells assigned to the niche with all other epithelial cells in a batch-aware manner. For each sample, gene-level effect sizes were calculated as the difference in log2-transformed mean expression between niche and non-niche cells. Sample-level effect sizes were aggregated across samples, and gene-level statistics were computed using one-sample t-tests against zero. Resulting t-statistics were used to generate preranked gene lists for each niche. Preranked gene set enrichment analysis was then performed against MSigDB Hallmark gene sets using GSEApy with 1,000 permutations.

### Spatial cell–cell communication analysis

Spatial ligand–receptor communication was analyzed using COMMOT-derived sender and receiver scores from CosMx whole-transcriptome spatial datasets^34^. For each sample, precomputed sender and receiver matrices, together with ligand–receptor annotations, were imported and matched to the integrated spatial object using sample identifiers and cell IDs. Ligand–receptor features were merged across samples by taking the union of detected features. Spatial neighbor graphs were reconstructed separately for each sample using cell centroid coordinates to place inferred communication within the local tissue context. COMMOT-derived signaling activity was then summarized within spatial niches ordered along the tubular–villous axis. Candidate pathways were selected based on TVA-enriched ligand–receptor programs identified by single-cell CellChat analysis and further prioritized according to their representation in the COMMOT output and enrichment in villous-associated spatial niches. These pathways were related to stromal remodeling, inflammation, and epithelial plasticity, and included non-canonical WNT, IL6, EGF-family, TGF-β-related, HGF–MET, and SPP1 signaling. For pathway-level visualization, COMMOT signaling scores were averaged within each spatial niche and row-wise z-scored. Representative ligand–receptor pairs within selected pathways were ranked according to their activity across villous score–ordered niches and visualized as heatmaps. To identify putative cellular sources and targets, sender and receiver scores for selected ligand–receptor pairs were averaged within cell populations annotated by spatial cell-type deconvolution. Sender and receiver heatmaps were generated across selected epithelial, stromal, myeloid, vascular, and immune populations, with values row-wise z-scored. In parallel, stromal Hallmark pathway scores were calculated in all stromal cells and averaged within spatial niches to relate inferred ligand–receptor activity to stromal remodeling programs.

### Nuclear morphology calculation

Nuclear segmentation and cell-type classification were performed using the publicly available Cerberus model, which simultaneously generates pixel-level nuclear instance segmentations and assigns each detected nucleus to one of six categories (epithelial, connective, lymphocyte, plasma cell, neutrophil, eosinophil)^81^. All subsequent analyses were restricted to epithelial nuclei. For each segmented epithelial nucleus, nuclear shape features included interpretable descriptors such as nuclear area, perimeter, circularity and solidity. The full list is provided in Supplementary Table 3. We also quantified intranuclear hematoxylin texture. For each nucleus, at a resolution of 0.5 µm per pixel, color deconvolution was applied to separate the hematoxylin component (Ruifrok–Johnston deconvolution). First-order intensity features comprised the mean, standard deviation, median, 25th and 75th percentiles, interquartile range, skewness and kurtosis of masked hematoxylin values. Second-order texture features were computed from gray-level co-occurrence matrices (GLCM). Contrast, dissimilarity, homogeneity, energy, correlation and angular second moment were extracted and averaged across orientations. Because tubular–villous architectural scores are defined at the image patch-level, per-cell measurements were aggregated to matching patches. For every patch, the mean and median of each nuclear shape and hematoxylin-texture feature were computed across the constituent cells. Epithelial spatial organization was summarized using a k-d tree over nuclear centroids within each patch: the mean, standard deviation and median of first nearest-neighbor distances, the mean distance to the three nearest neighbors, and the number of cells per patch (a measure of local cellular density) were recorded. Patches with villous scores between −0.25 and 0.25 were excluded to minimize the contribution of neutral or non-informative tissue regions to the tubular–villous comparisons (Table S3). Associations between villous score and nuclear shape and spacing features were first assessed across all patches from all patients using Spearman’s rank correlation (95% confidence intervals by Fisher’s z-transformation). Because patches from the same patient are not independent, we subsequently fitted, for each feature, a linear mixed-effects model with a random intercept per patient^82^. Because the features are rank-transformed and standardized, the resulting β coefficients represent patient-adjusted, rank-based effect sizes expressed in standard deviations of ranked feature values, allowing comparisons across features. To compare architectural extremes, highly tubular (score ≤ −0.5) and highly villous (score ≥ 0.5) patches were also compared, with β representing the patient-adjusted villous-minus-tubular difference. Models were fitted by restricted maximum likelihood. The 95% Wald confidence intervals were reported and p-values were adjusted (Benjamini–Hochberg). Hematoxylin intensity and texture are affected by staining differences between slides, so these features were not pooled across patients. Instead, associations with villous score were computed within each slide, using only that slide’s non-neutral patches (slides with at least 10 such patches). Because chromatin texture measures depend on nuclear size, we used partial Spearman correlation adjusted for nuclear area to account for potential confounding by nuclear size^83^.

### TITAN-based villous–tubular architectural scoring

TITAN, a whole-slide image (WSI)–level foundation model, was applied to derive continuous architectural scores for the TVA samples^84^. The standard TITAN pipeline uses CONCH v1.5 patch embeddings and aligns slide-level image representations with text embeddings in a shared embedding space through contrastive learning.

For each TVA whole-slide image, the corresponding TITAN slide-level embedding e_s was extracted. To quantify architectural patterns, two text prompts representing tubular and villous adenoma morphology were defined: ‘A whole-slide H&E image of a colorectal tubular adenoma’ (p_t) and ‘A whole-slide H&E image of a colorectal villous adenoma’ (p_v), respectively. These prompts were encoded using the TITAN text encoder T(.), yielding text embeddings e_v = T(p_v) and e_t = T(p_t), respectively.

Cosine similarity between the slide embedding and each text embedding was calculated as:

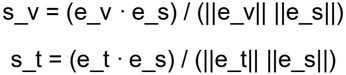

The villous score was defined as:

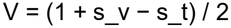

The resulting score provides a continuous measure of relative architectural alignment, with higher values indicating greater similarity to villous morphology and lower values indicating greater similarity to tubular morphology.

### Histopathological validation of whole-lesion villous scoring

A random subset of 100 TVAs was selected from the 909-lesion cohort for histopathological validation. Villous proportions were independently estimated by two pathologists, and the mean estimate was used as the reference. The association with TITAN-derived villous scores was assessed using Spearman correlation. Interobserver agreement was evaluated using a two-way random-effects, absolute-agreement intraclass correlation coefficient [ICC(2,1)]. Ninety-five percent confidence intervals were estimated using 4,000 lesion-level bootstrap resamples.

### Patch-derived architectural burden and comparison with whole-lesion villous score

To summarize regional tubular–villous architecture at the lesion level, continuous CONCH-based patch scores were separated into positive villous-like and negative tubular-like components. Villous burden was calculated as the mean positive component across all patches within a lesion, with negative scores set to zero. Tubular burden was calculated as the mean absolute magnitude of the negative component, with positive scores set to zero. Because these values were averaged across all patches, they capture both the extent of villous- or tubular-like regions and the strength of the corresponding architectural signal. Villous and tubular burden were compared with the TITAN-derived whole-lesion villous score using Spearman rank correlation.

### Bulk transcriptomic and somatic mutation data

Bulk transcriptomic data were available for 909 TVAs and an additional 420 TAs from INCISE cohort, which were used as a reference for TA-to-TVA transcriptional comparisons. Somatic mutation data were generated using the SureSelect CD Glasgow Cancer Plus Panel (Agilent Technologies), a hybrid capture-based targeted sequencing panel covering 353 cancer-associated genes. Precalled somatic variants were obtained from the INCISE cohort, with mutation data available for 383 TVAs, of which 359 could be matched to the histomorphological and transcriptomic dataset analyzed here and were retained for genotype-related analyses. TA and TVA samples were profiled using the same TempO-Seq platform and the data were processed and quality-controlled in RStudio (R 4.2.3). Probe-level quality control was conducted by calculating variance across samples using the sapply function. Probes with variance below the 25th percentile were removed (n = 5,640). Low-quality samples with total read counts below the 95% confidence interval (< 2.28 × 10 counts) were excluded. Batch effects were corrected using ComBat_seq (sva v3.46.0). Probe identifiers were mapped to gene symbols, and duplicated genes were collapsed using the MaxMeans function (WGCNA v1.72-1), resulting in 14,993 genes.

Unless otherwise specified, analyses of continuous villous architecture were restricted to the 909 TVAs, whereas TA samples were included only in analyses comparing transcriptional features between TA and TVA. For bulk analyses, literature-derived epithelial signatures were scored using ssGSEA, whereas Hotspot module activity was calculated as the mean gene-wise standardized expression of the constituent genes.

### GOTFlow-derived TA-to-TVA transcriptional score

To quantify the TA-to-TVA transcriptional transition at the sample level, the 1,000 genes with the strongest positive and 1,000 genes with the strongest negative GOTFlow TA-to-TVA weights were selected. Gene expression was normalized to CPM, log2-transformed as log2(CPM + 1), and standardized by gene-wise z-scoring across TA and TVA samples. A sample-level GOTFlow TA→TVA score was then calculated as the weighted mean of standardized gene expression using the corresponding GOTFlow weights, normalized by the sum of the absolute weights. TVA samples were divided into low, intermediate and high villous-score tertiles using rank-based quantile grouping. The association between the continuous villous score and the GOTFlow TA→TVA score was assessed using Spearman correlation.

### ElasticNet-based identification of villous-associated genes and construction of the villous gene expression signature

Processed expression data were integrated with villous morphology scores at the sample level, and only samples with available villous scores were retained. Villous scores were standardized using z-transformation. Gene expression values were log2-transformed, and the top 2,000 most variable genes were selected based on variance. The dataset was randomly partitioned into training (80%, n = 727) and test (20%, n = 182) sets using a fixed random seed (42). Within the training set, an ElasticNet regression model with 5-fold cross-validation was fitted to predict villous score, evaluating l1_ratio values of 0.8, 0.9, 0.95, and 1.0. Genes with non-zero coefficients were retained as candidate villous-associated genes.

Candidate genes were subsequently evaluated in the held-out test set using univariable ordinary least squares regression against villous score. P values were adjusted for multiple testing using the Benjamini–Hochberg procedure, and genes with a false discovery rate (FDR) < 0.05 were considered significantly associated with villous morphology. They were separated into positively and negatively associated groups according to the direction of their regression coefficients. Gene expression values were log2-transformed and standardized across samples (z-score normalization). The villous signature score for each sample was calculated as the mean standardized expression of positively associated genes minus that of negatively associated genes. The original test subset, which was also used for final gene selection, was subsequently included in a sensitivity analysis of the association between the villous transcriptional signature and HGD.

### NMF-based transcriptional decomposition and pathway enrichment analysis

Non-negative matrix factorization (NMF) was applied to genes selected by ElasticNet (non-zero coefficients) to identify transcriptional configurations within the villous-associated gene set. Prior to matrix decomposition, gene expression values were rescaled to non-negative values using min–max normalization. NMF models were fitted with component numbers ranging from 2 to 6. The number of components was selected based on reconstruction error and clustering stability assessed by the adjusted Rand index across repeated runs. A three-component solution was retained as a parsimonious and stable solution. Each sample was assigned to a molecular subgroup based on its dominant program, defined as the program with the highest weight in the sample-specific coefficient matrix. Associations between NMF-defined subgroups and villous morphology were evaluated using both the villous score and the villous transcriptional signature. Differences between groups were assessed using parametric or non-parametric tests as appropriate, with pairwise comparisons adjusted using the Benjamini–Hochberg procedure. For pathway-level analysis, differential expression was performed between each NMF-defined subgroup and all remaining samples using Welch’s t-test. Genes were ranked by t-statistic and subjected to preranked gene set enrichment analysis using GSEApy with 1,000 permutations. Gene set collections included Hallmark, Reactome, KEGG, and Gene Ontology Biological Process. Pathways with false discovery rate (FDR)-adjusted q-values < 0.05 were considered significantly enriched.

### Polyp TempO-Seq data cell-type deconvolution

Cell-type deconvolution was performed using the same pipeline as described for the colorectal cancer cohort, including construction of single-cell reference profiles and estimation of cell-type proportions using Bisque.

### Statistical analysis of polyp epithelium cell states and clinical associations

Analyses involving somatic mutation status were restricted to the 359 TVAs with available mutation data. Comparisons between KRAS-mutant and wild-type samples were performed using two-sided Mann–Whitney U tests for continuous variables and Fisher’s exact tests for binary variables. Effect sizes were quantified using Cliff’s delta for continuous variables and log2-transformed odds ratios (ORs) for binary variables. P values were adjusted for multiple testing using the Benjamini–Hochberg false discovery rate (FDR) method.

Correlations between epithelial programs and villous score were assessed using Spearman’s rank correlation, with FDR correction applied across all tested programs.

A regression-based mediation-style analysis was used to assess whether epithelial-state composition could account for part of the association between KRAS status and villous morphology. Candidate programs were prioritized based on their correlation with villous score. For each program, linear regression models estimated the KRAS–villous association before and after adjustment for the epithelial program, together with the KRAS–program and adjusted program–villous associations. The proportional reduction in the KRAS regression coefficient after inclusion of the epithelial program was used to estimate the proportion of the KRAS–villous association accounted for by that program. P values were corrected using the Benjamini–Hochberg FDR procedure. Programs were evaluated separately, and results were interpreted as mediation-style associations rather than evidence of causal mediation.

### Multivariable analysis of pathway activity and villous architecture

Pathway activity was estimated from bulk transcriptomic data using ssGSEA. Associations between pathway activity and whole-lesion villous score were assessed using separate multivariable linear regression models for each pathway. Villous score and pathway activity were standardized before model fitting. Models were adjusted for KRAS mutation status, age, sex, polyp size (≥10 mm), number of polyps at the index colonoscopy, and lesion location. The number of polyps was log-transformed before standardization. Standardized regression coefficients, 95% confidence intervals and P values were reported.

### Association between villous signature and high-grade dysplasia

The association between the villous transcriptional signature and high-grade dysplasia (HGD) was assessed using logistic regression. The composite villous signature score was standardized across TVA samples by subtracting the cohort mean and dividing by the standard deviation; odds ratios therefore represent the effect of a one-standard-deviation increase in the signature score. HGD status was defined as a binary outcome (low-grade/non-HGD versus high-grade dysplasia). Univariable and multivariable logistic regression models were fitted, with the multivariable model adjusted for age, sex, polyp size, lesion location and number of polyps at the index colonoscopy. Differences in villous signature scores between HGD and non-HGD lesions were additionally quantified using Cliff’s delta and the corresponding rank-based AUC, with 95% confidence intervals estimated from 3,000 stratified bootstrap resamples. The HGD association was additionally assessed in the original 20% test subset using univariable logistic regression. As the fully adjusted model did not converge because no HGD cases occurred among lesions smaller than 10 mm, an adjusted sensitivity analysis was restricted to lesions ≥10 mm, retaining the remaining covariates.

### Time-to-event analysis of metachronous lesions

Time-to-event analyses were performed to assess the association between quantitative villous architecture and subsequent metachronous lesions in the INCISE TVA cohort. Clinical follow-up data were integrated with lesion-level villous scores at the patient level. Follow-up time was calculated from the date of the index colonoscopy to detection of the endpoint of interest or censoring.

Metachronous lesions were classified as non-advanced or advanced according to the definitions used in the original INCISE cohort study^31^. Advanced lesions included adenomas or serrated polyps ≥10 mm, adenomas with high-grade dysplasia, serrated polyps with dysplasia, or colorectal cancer. Metachronous polyps not meeting these criteria were classified as non-advanced. Because follow-up ended after detection of the first metachronous lesion, non-advanced and advanced lesions were treated as mutually competing first events. For cumulative-incidence analyses, the alternative lesion category was treated as a competing event. For cause-specific Cox analyses, patients experiencing the competing lesion category were censored at the time of its occurrence. Patients remaining free of metachronous lesions were administratively censored at the end of the specified follow-up window.

We first compared baseline villous scores between patients with and without a subsequently detected metachronous lesion using a two-sided Mann–Whitney U test. Effect sizes were summarized using Cliff’s delta and the corresponding rank-based AUC, with 95% confidence intervals estimated from 3,000 stratified bootstrap resamples. For time-to-event analyses, a 6-month landmark was applied to reduce the influence of lesions detected very shortly after the index procedure, which may include lesions already present but not detected at baseline. Follow-up therefore began 183 days after the index colonoscopy, and patients without follow-up beyond this landmark were excluded. Events occurring before the landmark were not included in the corresponding time-to-event analyses. After applying the landmark criteria, 908 of the 909 patients were retained for the time-to-event analyses. The primary analyses evaluated non-advanced and advanced metachronous lesions occurring between 6 months and 6 years after the index colonoscopy. For visualization, patients were stratified into quartiles according to villous score. Cumulative incidence functions were estimated accounting for the competing lesion category, and differences between villous-score quartiles were assessed using Gray’s test.

Multivariable cause-specific Cox proportional hazards models were fitted separately for non-advanced and advanced metachronous lesions. Villous score was modeled as a continuous variable standardized to one standard deviation. Models were adjusted for age, sex, index polyp size, number of polyps at the index colonoscopy, lesion location and baseline dysplasia status. Hazard ratios (HRs) with 95% confidence intervals (CIs) were reported. The incremental contribution of villous score was assessed by comparing models with and without villous score using likelihood ratio tests and changes in Harrell’s C-index, with both models fitted to the same complete-case samples. The proportional hazards assumption was assessed using Schoenfeld residuals-based tests. No evidence of non-proportional hazards was detected for villous score in either the non-advanced (P = 0.432) or advanced lesion model (P = 0.762). Right-sided location showed evidence of non-proportionality in the advanced lesion model (P = 0.014), for which a sensitivity analysis allowing its effect to vary with log-transformed follow-up time was performed.

To examine whether the association varied according to follow-up duration, sensitivity analyses were performed using the same 6-month landmark while progressively restricting the maximum follow-up time to 2, 3, 4, 5 or 6 years after the index colonoscopy. Separate multivariable cause-specific Cox proportional hazards models were fitted for non-advanced and advanced metachronous lesions at each follow-up window using the same covariates as in the primary analysis. Hazard ratios and 95% confidence intervals for villous score were reported for each window. These analyses were exploratory, and P values were not adjusted for multiple comparisons across the overlapping follow-up windows.

### Statistical analysis

Unless otherwise specified, all statistical analyses were performed using two-sided tests. Comparisons between two groups were conducted using the Mann–Whitney U test, and comparisons across multiple groups were performed using the Kruskal–Wallis test. Correlations were assessed using Spearman’s or Pearson’s correlation coefficients. Multiple testing correction was performed using the Benjamini–Hochberg false discovery rate (FDR) method where applicable. Significance thresholds are indicated in the figure legends and defined as ns (not significant), *P or FDR < 0.05, **P or FDR < 0.01, ***P or FDR < 0.001, and ****P or FDR < 0.0001.

## Acknowledgements

S.T. and S.V are supported by the IMMUcan project. The IMMUcan project has received funding from the Innovative Medicines Initiative 2 Joint Undertaking under grant agreement No 821558. This Joint Undertaking receives support from the European Union’s Horizon 2020 research and innovation programme and EFPIA. IMI.europa.eu. S.T. is supported by a Fundamental Clinical Research mandate (FKO) from KU Leuven (DOC/FKOV26001). S.T., S.V. and Z.H. are supported by KULeuven internal research funds (C24M/22/055) and the Research Foundation Flanders (FWO, G0C9620N). T.V., K.V., N.V. and E.V.V. are supported by KU Leuven (C14/22/125, Opening the Future), the Research Foundation Flanders (FWO, G005923N and I009724N), Stichting Tegen Kanker (F/2024/2744) and Vlaamse Veerkracht (VV023-06 “PRISMO”). Research in the Moscat and Diaz-Meco laboratories is supported by grants from the National Institutes of Health: R01CA265892 and R01CA275846 to J.M.; R01CA277857 to M.T.D.-M.; and R50CA265332 to A.D.; J.M. and M.T.D.-M. are Homer T. Hirst III Professors of Oncology in Pathology.

## Author contributions

Conceptualization: Z.H., M.E., F.M., S.N., H.P., S.T.

Data curation: Z.H., M.E., Ai.S., F.V.B., Y.H., N.F., S.N.

Formal analysis: Z.H., M.E., K.Y., P.K., N.F. Funding acquisition: H.P., S.T.

Investigation: Z.H., K.Y., B.V.d.B., Y.M., M.D., A.A., A.M.-O., A.D., M.L.R., A.W., V.V.d.V., E.V.V., N.V.,

K.V., A.S.McL., G.R., R.B., P.L., P.B., Ph.D., Pi.D., F.T.B., G.D.H., X.S.

Methodology: Z.H., M.E., K.Y., P.K., N.F., S.N.

Resources: G.L., S.McS., T.M., M.T.D.-M., J.M., Al.S., Th.V., F.M., J.E., S.T.

Supervision: F.M., S.N., H.P., S.T.

Validation: Z.H., K.Y., Tr.V.

Project administration: S.V.

Visualization: Z.H., M.E., P.K., S.N.

Writing -original draft: Z.H., H.P., S.T.

Writing -review & editing: All authors.

## Data and Code availability

Previously published human and mouse single-cell RNA-seq datasets from Hong et al.^32^ were obtained from the European Genome-phenome Archive (EGA; EGAS50000001816, pending release) and the Gene Expression Omnibus (GEO; GSE280631), respectively. Newly generated human single-cell RNA-seq data have been deposited in the EGA under accession number EGAS50000002290 (pending release). Previously published whole-transcriptome CosMx spatial transcriptomic data were obtained from Zenodo (10.5281/zenodo.15574384). The publicly available colorectal cancer bulk transcriptomic dataset was obtained from GEO (GSE39582). Bulk transcriptomic data and associated histopathological and clinical information from the INCISE cohort were obtained through the INCISE consortium. All other supporting data, supplementary tables and custom analysis code are available from the corresponding author upon reasonable request, subject to applicable data-sharing restrictions.

## Tables

**Supplementary Table 1. Clinical cohorts, sequencing datasets, sample characteristics, and histopathological quantification used in this study**

**Supplementary Table 2. Epithelial signatures, cell-state annotations, pathway enrichment and cell–cell communication analyses**

**Supplementary Table 3. Epithelial nuclear morphology, hematoxylin texture and spatial organization associated with regional villous architecture**

**Supplementary Table 4. Genes, signatures, and statistical results associated with quantitative villous architecture**

